# The spatio-cellular architecture of the human and mouse caudal brainstem

**DOI:** 10.64898/2026.12.08.772248

**Authors:** Georgina K. C. Dowsett, K. Alexa Lang, Sheridan H. Littleton, Elliot H. von Rein, Marvin Feldmann, Muye Tong, Mette Q. Ludwig, Kara Rainbow, Varsha Pramod Rao, Thomas Brown, Hsiao-Jou Cortina Chen, Irene Cimino, Lucy A. Bedwell, Frank Reimann, Clemence Blouet, John A. Tadross, Paul Richards, Sofia Lundh, Brian Y.H. Lam, Lukas Steuernagel, Giles S.H. Yeo

## Abstract

The dorsal vagal complex (DVC) in the caudal brainstem is implicated in the control of food intake, metabolism, nausea and aversion. Here, we construct two spatio-cellular atlases of the DVC, for both human and mouse, comprising 360,531 and 558,502 cells, respectively. Combining this with high-resolution spatial transcriptomics from both species, we precisely map 83.5% of human and 90.5% of mouse cell types in the caudal brainstem. Cross-species analysis demonstrated high conservation between neuronal clusters, with 91.9% of human clusters having a mouse equivalent. Focusing on clusters expressing receptors targeted by current anti-obesity therapeutics, we find that expression of these receptors is conserved in area postrema neurons, while neurons residing in the nucleus of the solitary tract show divergent patterns of expression, highlighting the importance of studying the DVC neuro-circuitry in the human context. Collectively, this will serve as an important resource for understanding the mechanisms of action and tolerability of existing and future treatments.

## Introduction

The dorsal vagal complex (DVC) is a collection of nuclei situated in the caudal brainstem, within the hindbrain, at the interface of the central nervous system and the periphery. It is home to the area postrema (AP), a circumventricular organ (CVO) located adjacent to the fourth ventricle, which can detect circulating chemical messengers in the blood and transduce them into neural signals, thus relaying information to other brain areas^1^. Adjacent to the AP is the nucleus of the solitary tract (NTS), a neuronally heterogeneous region that receives direct input from multiple locations, including gustatory information from cranial nerves, and postprandial signals via vagal afferents, thereby acting as a visceral sensory relay station within the brain^2^. Below the NTS is the dorsal motor nucleus of the vagus (DMX), a collection of vagal motor neurons that provide parasympathetic input to the digestive tract and other peripheral organs^3^. Both the AP and NTS have been implicated in the regulation of appetite, as well as nausea and aversion, with multiple therapies for the treatment of obesity that are currently either in clinical trials or already on the market, targeting key receptors expressed within one or both nuclei^4^.

Receptors for both incretin hormones, glucagon-like peptide-1 (GLP-1) and glucose-dependent insulinotropic polypeptide (GIP) are expressed in DVC nuclei. The weight-loss effects of the GLP-1 receptor (GLP-1R) mono-agonist semaglutide, and the GLP-1R and GIP receptor (GIPR) dual-agonist tirzepatide, are mediated, in part, through signalling *via* the DVC^5–7^. Research in mice has suggested differential functions of AP and NTS GLP-1R or GIPR expressing neurons in aversion and feeding behaviour, pointing to an intricate circuitry underlying the effects of incretin analogues^6,8,9^. The DVC is also a major site of action for the hormone amylin, where it binds and activates calcitonin receptors (CALCR) coupled to receptor activity-modifying proteins (RAMPs). Amylin analogues, such as cagrilintide, cause weight-loss in humans^10^. In a Phase 3 trial, the combinatorial therapy of cagrilintide with semaglutide produced greater mean weight loss than either component alone^11,12^, with single molecule dual agonists for both the amylin and GLP-1 receptors also in development^13^. Additionally, growth differentiation factor 15 (GDF15), a sentinel hormone that conveys states of somatic stress to the brain thus influencing appetite through aversive pathways, acts exclusively through GDNF family receptor alpha-like (GFRAL) receptors in the AP and NTS^14–16^ and antagonism is being explored to treat cancer induced cachexia^17^.

Given the therapeutic focus on the DVC in appetite and body-weight regulation, enhancing our understanding of its molecular architecture in humans is crucial. There have been initial efforts towards profiling the whole human brain, which produced some data from medulla oblongata samples but with no direct focus on the DVC^18^. Similarly, the Allen Brain Cell (ABC) atlas and other whole mouse brain single cell and spatial transcriptomics (ST) datasets^19,20^ provide a highly detailed characterisation of distinct neuronal subtypes throughout the brain, however the caudal brainstem areas remain relatively under-represented, in terms of high-resolution spatial information. Moreover, other studies have used single-cell or single-nucleus RNA-sequencing (snRNAseq) to profile gene expression in the DVC and surrounding regions in mouse, rat and more recently non-human primate^21–24^, and provided a comprehensive spatial map of the rat DVC^21^. However, reconstruction of the spatial composition in the mouse DVC remains limited. Additionally, an in-depth single-cell reference atlas and cell type taxonomy focusing on the human medulla oblongata or DVC has not yet been published.

We have previously generated single-cell atlases of the mouse and human hypothalamus^25–27^. Leveraging our computational pipelines from those studies, and developments in ST technologies, we create two equivalent atlases of the human and mouse hindbrain. We combine snRNAseq of 360,531 human cells with ST to construct a spatio-cellular transcriptional map of the human DVC, which we call HINDMAP. We also integrate data from 13 separate murine single-cell datasets encompassing 558,502 cells, combined with ST, to create an equivalent map of the mouse DVC (HindMap). We integrate these two atlases across species, allowing us to compare spatial mapping of cell types, transfer findings from mouse to human, and uncover critical differences in expression patterns of drug target receptors in the AP and NTS.

## Results

### A high resolution spatio-cellular atlas of the human DVC

To profile the cellular and spatial architecture of the human caudal brainstem, we processed medulla oblongata samples from up to 6 donors for snRNAseq and ST (see Methods, Figure 1A, Supplementary Table 1). To generate the snRNAseq reference atlas, we sequenced a total of 312,099 high-quality nuclei (median 4069 genes and 11,922 counts per nucleus). Using our previously developed atlas construction pipeline^26^, we integrated our data with 48,432 nuclei from 3 donors of a previously published snRNAseq atlas of the human brain (Supplementary Table 1)^18^. Our final reference atlas contains 360,531 nuclei, 137,188 of which are neurons (Extended Data Figure 1A-C).

**Figure 1:**
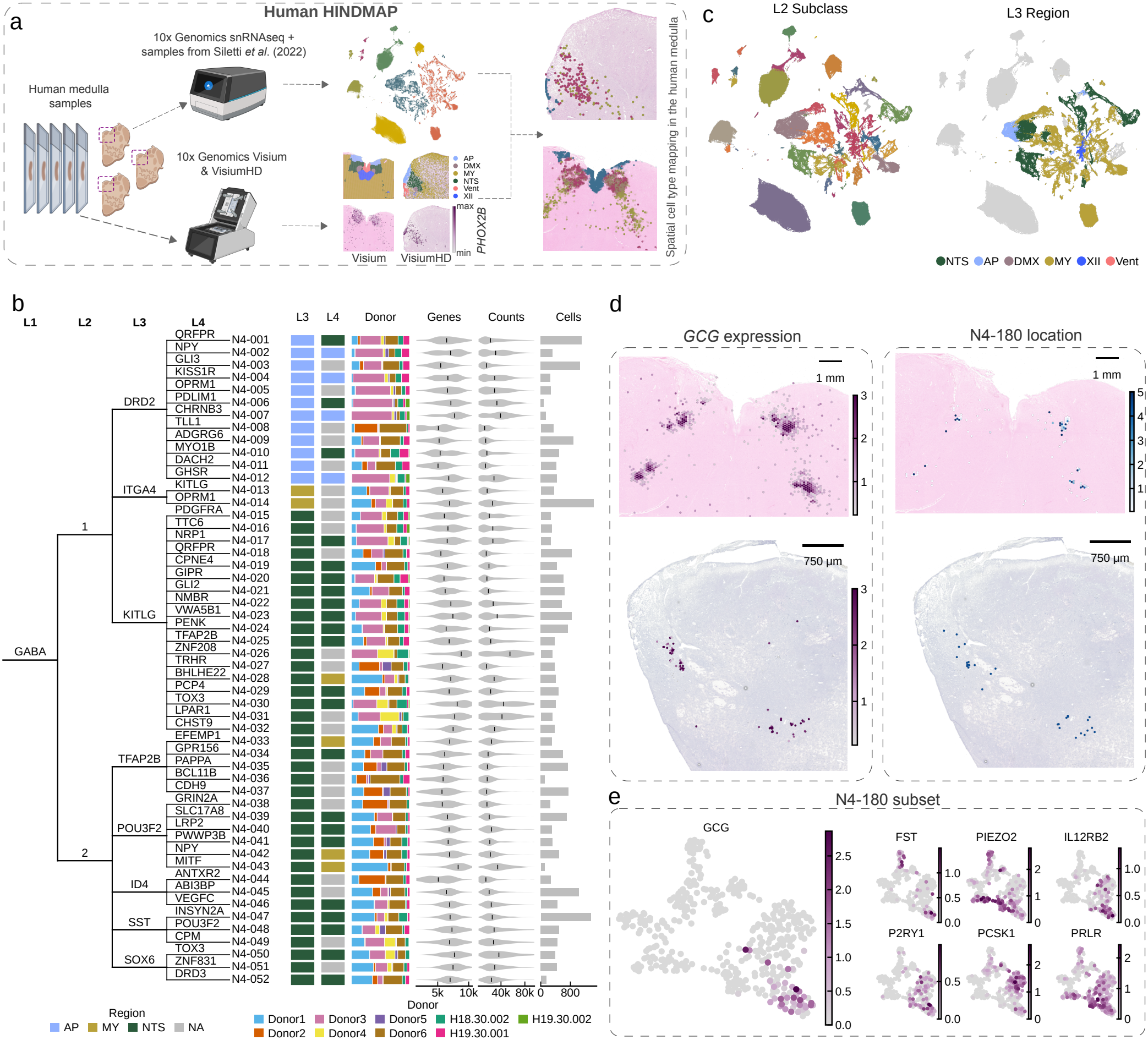
A spatio-cellular atlas of the human caudal brainstem. **(A)** Overview schematic of pipeline for generation of human HINDMAP. Schematic elements created with Biorender.com **(B)** Dendrogram of GABAergic neurons in human HINDMAP assigned DVC domain at L2. Dendrogram shows clustering levels from L1-L4, where each branch is labelled by the part of the cluster name appended at the given level. L4 cluster IDs are annotated at the end of each branch. For each L4 cluster, we provide the L3 and L4 region annotation, the contribution share of each donor, violin plots showing the number of detected genes and counts per nucleus (vertical lines indicating median), and the number of nuclei per cluster. **(C)** UMAP plots of snRNAseq data from human HINDMAP, coloured by subclass (L2; left), and L3 region assignment (right). **(D)** (Left) *GCG* transcript expression in a whole medulla Visium section (hsVis_FFPE_03) (top) and hemi-medulla VisiumHD section (hsHD_FF_05) (bottom). Scale max is set to 3 log-normalized counts. (Right) Spatial mapping abundance values of cluster N4-180 in a Visium section (top; scale limits set to 0.05-5) and a VisiumHD section (bottom). **(E)** UMAP plots of N4-180 subset, showing log-normalized expression of *GCG* and other marker genes. AP = area postrema, NTS = nucleus of the solitary tract, DMX = dorsal motor nucleus of the vagus, MY = medulla, XII = hypoglossal nucleus, Vent = ventricle.

Cell types were annotated in a multi-level hierarchical taxonomy (see Methods) at up to five increasingly granular levels (Supplementary Tables 2-3). At the cell class level (L1), the dataset splits into six classes, comprising glutamatergic and GABAergic neurons, as well as non-neuronal classes including astrocytes and ependymal cells, oligodendrocytes and their precursor cells (OPCs), vascular cell types, and immune cells. At the subclass level (L2) we split the non-neuronal cells into 13 populations, identifying e.g., T cells, microglia, macrophages, monocytes, distinct vascular subtypes and choroid plexus cells (Extended Data Figure 1D). The non-neuronal subclasses are further divided into 52 supertypes (L3) and 56 clusters (L4). On the other hand, neurons show greater heterogeneity: at the subclass (L2), supertype (L3), cluster (L4) and subtype (L5) levels they split into 22, 85, 246, and 385 clusters respectively. We highlight the cell type taxonomy up to L4 of the neuronal subclasses present in the DVC to depict its diversity, and show coverage across different donors and dataset quality in Figure 1B and Extended Data Figure 1E.

To complement the snRNAseq atlas, we took sections spanning the rostro-caudal axis of the AP/NTS region from the three of the same donors and included five whole medulla oblongata coronal sections from additional donors and performed 10x Genomics Visium (19 sections, 50µm resolution) and/or VisiumHD (5 sections, 2µm resolution) to spatially profile gene expression in the DVC and surrounding regions (Figure 1A; Extended Data Figure 2A-B). We performed region enrichment analysis through integration of our snRNAseq reference atlas with the ST data (see Methods, Extended Data Figure 2B-D, Supplementary Tables 3-4). We confidently assigned regions to 71/85 neuronal L3 supertypes and 108/246 neuronal L4 clusters. Overall, we found that the transcriptional similarity of cell types reflects their anatomical proximity: L3 supertypes belonging to the same L2 subclass were generally assigned to the same or adjacent regions (Figure 1B-C). Using the high-resolution spatial mapping, we determine which populations are located within the DVC (21/85 at L3), resolve localization of supertypes and clusters to the AP or NTS (Figure 1B, Extended Data Figure 1E), and identify which populations reside in the surrounding regions of the medulla.

The NTS and nearby intermediate reticular nucleus (IRN) are the brain’s major sources of GLP-1 producing neurons^28^. In ST sections, we observed two spatially distinct regions with cells expressing the gene encoding pre-proglucagon (*GCG;* Figure 1D), one in the NTS and the other ventral to the DVC. One L4 snRNAseq cluster expresses *GCG* (N4-180 Glu_6_OTP_BDNF MY) and its predicted location overlaps with these two regions of *GCG* expression in the ST data (Figure 1D). Upon close examination, we find that expression of *GCG* is limited to a smaller subcluster, which also co-expresses *PCSK1 (*required for converting pre-proglucagon into its active constituents), receptor genes *PRLR, P2RY1* and *IL12RB2* and the mechanosensitive ion channel *PIEZO2 (*Figure 1E), highlighting how our resource can be used to investigate specific human cell types both spatially and molecularly.

### Mapping the mouse caudal brainstem with high spatial resolution

To generate a unified reference atlas with an informative cell type annotation, we developed mouse HindMap: a spatio-cellular atlas of the mouse caudal brainstem. We integrated 12 publicly available and one internal snRNAseq datasets together with high resolution ST, thus providing a dedicated spatial atlas of the mouse DVC (Figure 2A, Extended Data Figure 3-4, Supplementary Tables 5-9). Mouse HindMap consists of 558,502 snRNAseq cells (270,448 neurons), which are clustered and annotated at up to 5 distinct cell taxonomy levels, with 487 clusters at L4 (432 neuronal; Extended Data Figure 3A).

**Figure 2:**
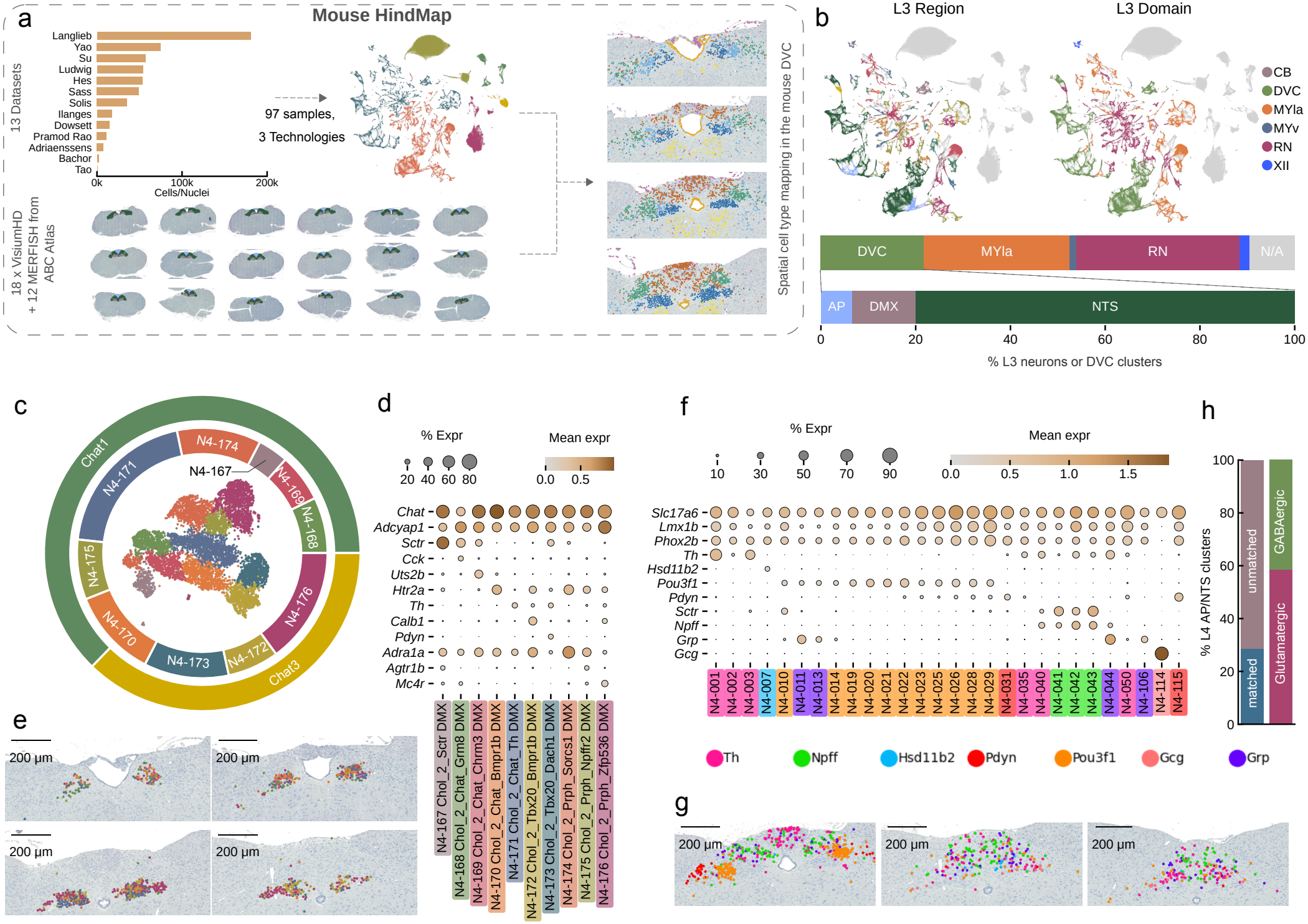
Mouse HindMap provides improved granularity and high-resolution spatial mapping of caudal brainstem populations. **(A)** Overview schematic of pipeline for generation of mouse HindMap. **(B)** Top: UMAP plots coloured by L3 region assignment (left) and L3 domain assignment (right). Bottom: Composition bar plots showing the percentage of neuronal clusters assigned to each domain, and the percentage of clusters from the DVC domain assigned to each region. **(C)** UMAP plot of subclass N2-15, coloured by L4 clusters. Surrounding the UMAP is a donut plot showing the proportion of cells from the Ludwig et al.^30^ data assigned to each L4 cluster from mouse HindMap (inner ring), and to each cluster from the original analysis (outer ring). **(D)** Dot plot showing expression of marker genes in the 10 DMX clusters. Cluster labels match the colours in (C). **(E)** Spatial plots showing transferred labels of the 10 DMX clusters (mmHD_FFPE_01, mmHD_FFPE_03, mmHD_FFPE_06, mmHD_FFPE_10). Colours match plots in (C-E). **(F)** Dot plot showing expression of markers used in^31^ in selected L4 clusters. Cluster labels are coloured by the marker gene they are selected to represent. **(G)** Spatial plots showing the transferred labels of clusters selected to represent the marker genes used in ^31^ (mmHD_FFPE_04, mmHD_FFPE_10, mmHD_FFPE_13). **(H)** Composition bar plots showing the percentage of L4 AP/NTS assigned clusters selected in the Gasparini analysis (matched) and further L4 AP/NTS clusters not represented in the Gasparini analysis (unmatched), and the percentage of these clusters that are glutamatergic or GABAergic. CB = cerebellum, DVC = dorsal vagal complex, MYla = lateral medulla, MYv = ventral medulla, RN = reticular nuclei; XII = hypoglossal, AP = area postrema, NTS = nucleus of the solitary tract, DMX = dorsal motor nucleus of the vagus.

To create a high-resolution ST atlas of the caudal brainstem, we generated VisiumHD ST data from 18 sections spanning the rostro-caudal axis of the DVC and combined it with 12 publicly available MERFISH sections^20^ (Extended Data Figure 4A-C). We aligned each VisiumHD section to the common coordinate framework v3 (CCFv3)^29^ and were able to assign spatial region annotations to 90.5% of neuronal L3 supertypes, and 86.3% of neuronal L4 clusters (Figure 2B, Extended Data Figure 4D, Supplementary Tables 9-11). 21.9% of neuronal L3 supertypes and 25.7% of all neuronal L4 clusters mapped to DVC nuclei (12 AP, 82 NTS or solitary tract (ts), and 17 DMX clusters at L4; Figure 2B), with Ludwig et al.^30^ and Yao et al.^19^ contributing the most cells (Extended Data Figure 3B). We additionally grouped together neighbouring regions into spatial domains such as DVC, lateral medulla (MYla), reticular region (Rn) (Extended Data Figure 4D, Supplementary Table 11). Again, the transcriptomically-defined taxonomy was closely corresponding to the anatomical location of clusters, allowing us to annotate L2 subclasses with the spatial domain assigned to the majority of their L3 children (see Methods; Figure 2B).

We compared our clustering annotation of mouse *Chat* expressing DMX neuronal populations to that of previously generated atlases of either the DVC^30^ or the whole brain^19^ (Figure 2C-E; Extended Data Figure 3D-F). At L2 we identify two cholinergic subclasses (N2-04 and N2-15) which display differential expression of *Adcyap1*, and *Gfra1*, (Extended Data Figure 3D), suggesting that one subclass is located in the DMX and the other in the neighbouring hypoglossal nucleus (XII)^3^, which is confirmed by our spatial mapping (Extended Data Figure 3D-E). The DMX subclass splits into ten distinct L4 clusters, each showing differential expression of receptors and neuropeptides, suggesting they respond to different signals and communicate to the periphery via different mechanisms (Figure 2D). For example, we found *Cck-* (N4-168) and *Pdyn*-expressing clusters (N4-173), which have previously been shown to innervate functionally opposing enteric neurons in the stomach and influence gastric motility^3^. In contrast, Ludwig *et al.^30^,* identifies only three *Chat* expressing clusters, of which two (Chat1 and Chat3) originate from the DMX, and the ABC atlas identifies six DMX clusters (Figure 2C, Extended Data Figure 3F-G). Our ten clusters showed specific spatial mapping to the DMX with differing abundances across the rostro-caudal axis (Figure 2E).

To further validate the spatial mapping of HindMap cell types, we turned to a previously published study that spatially mapped selected neuronal populations throughout the NTS^31^. We identified L4 clusters expressing the marker genes used by Gasparini et al. and compared the mapping of these clusters in our ST data with their previously reported locations (Figure 2F-G). We demonstrate that using mouse HindMap we could recapitulate all the spatial mappings generated by Gasparini et al.^31^’s orthogonal *in-situ* based approach, while being able to additionally map a further 28 glutamatergic and 39 GABAergic L4 clusters in the AP/NTS (Figure 2H).

The NTS and AP have been studied in detail using transgenic mouse models to elucidate the function of various neuronal circuits. By combining literature-derived information about function with expression profiles of marker genes and our spatial mapping^1,6,8,9,16,30,32–37^, we identified bona-fide candidate transcriptomic cell types for food regulation and aversive behaviour. Many *Cre*-line marker genes are broadly expressed and mark multiple transcriptomically distinct neurons, making it difficult to attribute findings to specific populations (Extended Data Figure 5, Supplementary Tables 12-13). Hence, we focused on candidate populations backed by multiple lines of evidence and cell type-specific marker gene expression. In total, we assign a role in food regulation and/or aversion to 8/12 L4 mouse AP clusters, 7/49 glutamatergic NTS clusters and 0/30 GABAergic NTS clusters. This includes, for example, three glutamatergic NTS aversion-related clusters (N4-041, N4-047 and N4-056), expressing genes such as *Cck*, *Tac1* and *Calb1* (Extended Data Figure 5A-C).

### Integration across species highlights conserved cell types and gene expression

Having established two comprehensive, independently explorable atlases of the human and mouse caudal brainstem, we next sought to investigate which cell types are found across both species and how gene expression is conserved between them. Following a similar approach as in our previous study on the hypothalamus^27^, we integrated neuronal cells and matched L4 clusters across species to analyse cluster conservation (Figure 3A, Extended Data Figure 6A, Supplementary Table 14, See Methods). We matched 91.9**%** of human neuronal clusters to equivalent mouse clusters; with only 20 unmatched human clusters (Figure 3B). For mouse, we found 94 unmatched clusters, but we also observed an enrichment of these especially in the MYla and Rn domains, which are likely under-sampled regions in human HINDMAP. In total, we identified 383 matched cluster pairs (Figure 3B). Comparison of the spatial region assignments of matched clusters revealed good concordance across species (Extended Data Figure 6B). Of the 197 matched cluster pairs where both species clusters were assigned a region at L4, 82.7% were a direct top region match. This suggests that cell types are well conserved within the DVC and the surrounding regions between mouse and human.

**Figure 3:**
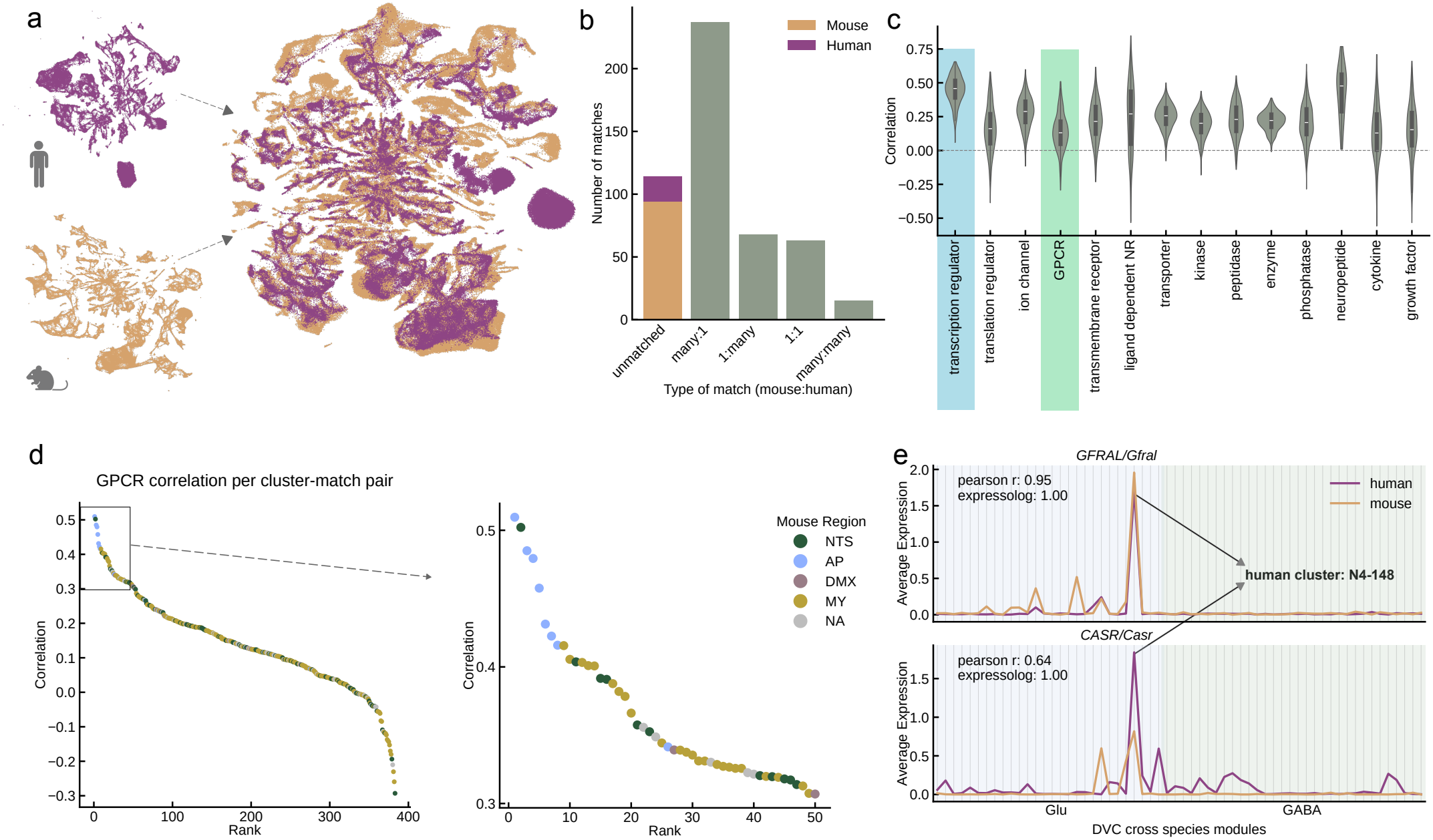
Integration of atlases across species highlights conserved cell types and gene expression. **(A)** UMAP plots of mouse and human neuronal subsets, and the integration of these two datasets, coloured by species. Schematic elements created with Biorender.com **(B)** Bar plot showing the number of each type of cluster match across species. **(C)** Violin plots showing the Pearson r distribution of log2-fold changes of genes between matched cluster pairs, stratified by gene class. Boxplots show the 25th, 50th and 75th percentiles with whiskers extending to datapoints up to a maximum of 1.5 times the interquartile range. Each value represents the correlation calculated across all genes within a category for one cluster match pair. **(D)** Ordered rank plot of GPCR log2-fold change correlations between cluster-matched pairs. Each point represents a cluster match pair, coloured by the mouse region annotation. Inset shows the first 50 ranked clusters. **(E)** Expressolog plots showing the average log-normalised expression of *GFRAL*/*Gfral* (top) and *CASR*/*Casr* (bottom) in cross species modules where at least one cluster is mapped to the DVC in one species (total of 60 modules). If a module comprises multiple clusters from the same species then expression is averaged across all clusters. Purple line shows average expression in human clusters, orange line shows expression in mouse clusters. Each vertical line is an x-axis tick, and each tick marks to the position of each cluster module. Pearson r correlation is calculated for a gene across all 60 modules. Expressolog score is also calculated and displayed (see Methods). Ligand dependent NR = ligand dependent nuclear receptor.

To inspect the conservation of genes which drive the molecular profile of matched brainstem cell types, we correlated the log2-fold changes of gene classes (e.g., transcription regulators) between each individual cluster match pair. We found that the expression of transcription regulators and neuropeptides is better conserved compared to G-protein coupled receptors (GPCRs), cytokines and growth factors (Figure 3C). Looking specifically into the correlation of GPCRs between matched cluster pairs, we found that matched clusters with the highest Pearson correlation are clusters that originate from the AP: of the top 5 cluster matches, 4 are AP-mapping, with one other in the NTS (Figure 3D). Interestingly, targets of current anti-obesity therapeutics (*GLP1R*, *CALCR* and *GIPR*) appeared as one of the top 3 conserved enriched GPCRs for each of the matched clusters (Extended Data Figure 6C).

The AP and NTS are implicated in the regulation of nausea and aversion, with DVC neurons expressing receptors that mediate or suppress nausea^38^. We therefore explored the expression of these receptors across the DVC (see Methods, Figure 3E, Extended Data Figure 6D) and found that *GFRAL* and *CASR*, whose activation results in conditioned taste aversion in mice^34^, showed high conserved expression in the same cluster module (containing human cluster N4-148 and mouse clusters N4-040, N4-039 and N4-033), however showed divergent expression profiles in other matched clusters (Figure 3E). Furthermore, the dopamine receptor gene *DRD2*, implicated in mediation of emesis through dopaminergic signalling within brainstem circuits^39^ showed widespread expression differences throughout matched DVC clusters (Extended Data Figure 6D).

### Conserved expression and location of non-neuronal cell types in the AP

We also integrated non-neuronal cells and matched clusters across species at the supertype level (Extended Data Figure 7A-C, Supplementary Table 15). We focused our analysis on tanycyte-like and ependymal cells, which play an important role in the accessibility of the AP to peripheral signals, and where we find an intriguing spatial and transcriptomic pattern. We identified three distinct populations of human ependymal cells, which line the 4^th^ ventricle and show a distinct dorso-ventral pattern of zonation (Extended Data Figure 7D-E). They are matched to three mouse ependymal clusters, albeit not in direct 1:1 matches, that exhibit conserved expression of many marker genes and that can be found lining the 4^th^ ventricle, and central canal more caudally (Extended Data Figure 7D-E).

We identified two tanycyte-like populations in humans, marked by expression of *WT1,* together with either *NPY5R* or *IGF1*. These subtypes show distinct spatial mapping in the DVC with NN3-29 localised in the AP, and NN3-32 lining the ventricle (Extended Data Figure 7D,F-G). In mouse we find two tanycyte-like cell types, which both correspond to the human cluster NN3-29. One of these expresses the canonical markers *Wif1* and *Wt1*, while the other exhibits distinctly different markers, such as *Npy*. Spatially the mouse tanycyte-like cells primarily reside in the AP, with the *Npy* expressing population (NN3-027) situated ventrally and closer to the central canal (Extended Data Figure 7G). Interestingly, another ependymal mouse cluster (NN3-015) shows low expression of *Wt1*, and was matched to the second human tanycyte cluster NN3-032, with its location resembling the spatial pattern observed in human. Collectively our observations point to a complex and partially conserved structure of ependymal cell types in the CVO of human and mouse.

### Identifying populations expressing targets of anti-obesity therapeutics

Previous work has highlighted the role of AP/NTS neurons in mediating the weight-loss effects of current anti-obesity therapeutics, such as semaglutide, in mice^5,21^. However, little is known about the molecular profile and distribution of receptors targeted by weight-loss drugs in the human DVC. Therefore, we investigated the expression of GPCRs which are targets of medications either currently indicated for the treatment of obesity or in late-stage clinical trials (‘drug target receptors’), including *GLP1R, GIPR, CALCR, MC4R, and GCGR*, in human HINDMAP and compared their expression profiles to mouse.

In total, we found 92 L4 clusters expressing *GLP1R*, *GIPR*, *CALCR* and/or *MC4R,* but no cluster with substantial expression of *GCGR* (Figure 4A-B; Extended Data Figure 8A, Supplementary Table 16, see Methods). Six of the non-neuronal L4 clusters expressed at least one of the receptors: *GIPR* expression is found in choroid plexus cells, and ependymal cells. We also observed some low-grade *GIPR* expression in some oligodendrocytes (e.g. NN3-46 at 6.1%; Extended Data Figure 8B). Interestingly, *CALCR* transcripts are found in microglia in humans (Extended Data Figure 8B). In mouse HindMap, only the *Gipr* expression in mature oligodendrocytes is recapitulated (Extended Data Figure 8B).

**Figure 4:**
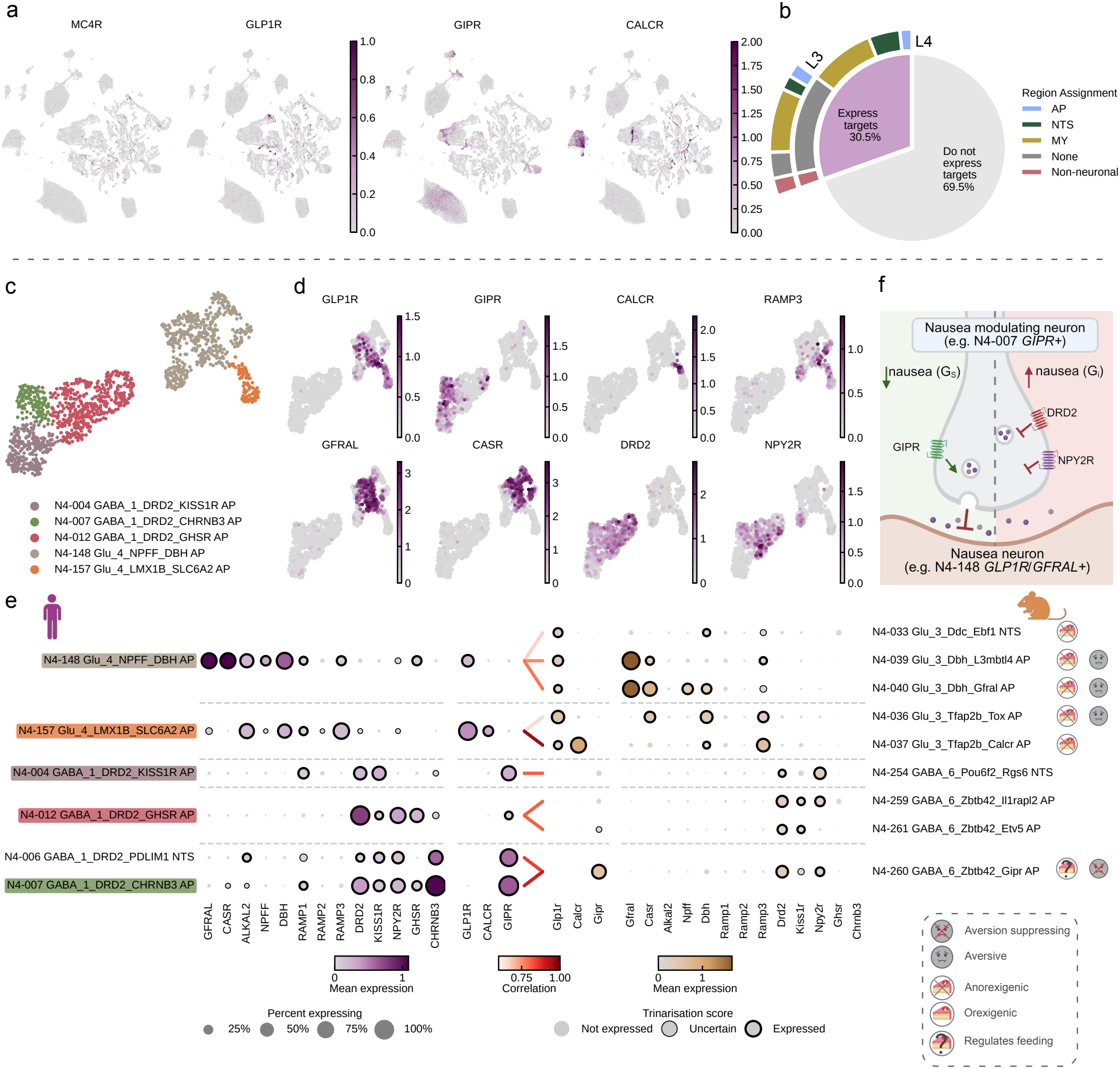
Characterization of neurons expressing drug targets for the treatment of obesity. **(A)** UMAP plots showing expression of drug target receptors in human HINDMAP. **(B)** Pie chart showing the percentage of L4 clusters in human HINDMAP that express at least one drug target receptor. Donut insets show the region assignment of clusters at L4, or L3 when no L4 assignment available. **(C)** UMAP plot of subset of AP mapping neurons that express drug target receptors in human HINDMAP, coloured by L4 clusters. **(D)** UMAP plots showing expression of drug target receptors and *RAMP3* (top row), as well as receptors implicated in nausea and aversion (bottom row). **(E)** Conservation dot plot showing expression of marker genes and receptors in human AP clusters (left, purple) and their matched mouse clusters (right, brown). Lines connecting the human and mouse clusters in the centre highlight cluster matches, with colour representing the correlation score. Thickness of outlines on dots in the dot plot represents the trinarisation score of each gene in each cluster. Mouse clusters are annotated with functions. Colours on human cluster names match (C). Schematic elements created with Biorender.com **(F)** Diagram displaying nausea modulating neurons in the AP. Figure created with Biorender.com.

Of the 86 human neuronal clusters that show expression of any of the receptors, 45 were assigned a region annotation at L4 (52.3%), where 27 of these were mapped outside of the DVC (Figure 4B). For additional clusters we inferred the region assignment based on the L3 parent supertype if available. Interestingly, four GABAergic clusters co-express *GLP1R* and *GIPR*, but all of them were mapped outside of the DVC, in a region outside the CVO so less likely to detect circulating hormones directly. N4-062 and N4-063 exhibit high co-expression of the incretin receptors, and also co-express *VIPR2* and *TRHR* respectively (Extended Data Figure 8C). Clusters N4-066 and N4-104 have lower co-expression of the incretin receptors and express *CCBE1* (N4-066) or *NPSR1* (N4-104). All four clusters showed spatial mapping to regions lateral to the DVC (Extended Data Figure 8C). Interestingly, clusters N4-062 and N4-063 are part of the same conserved cluster module, and match with two mouse clusters: N4-371, which has conserved expression of *Gipr* and N4-372, which has conserved expression of *Glp1r*. None of the matched mouse clusters showed co-expression of *Glp1r* and *Gipr*, and six out of the eight mouse clusters mapped to the spinal nucleus of the trigeminal (SPVI, SPVC), or the cuneate nucleus, regions which sit in the lateral medulla domain (Extended Data Figure 8C).

#### Area postrema neurons expressing targets of anti-obesity therapeutics are well conserved

Neurons in the AP are able to directly sense circulating hormones and obesity therapeutics. Here we identified five human L4 clusters that express either *GIPR*, *GLP1R* and/or *CALCR*, but not *MC4R* (Figure 4C-E). Two of these are glutamatergic and noradrenergic, expressing *GLP1R*, one of which also co-expresses *CALCR*. The other three are GABAergic, expressing *GIPR* (Figure 4C-E). We find that the five human AP clusters are conserved in mouse and are matched to nine mouse L4 clusters which show a similar pattern of drug target receptor expression (Figure 4E). Interestingly, four of five clusters are also implicated in nausea and sickness behaviours through expression of *DRD2* or *GFRAL*, and three of five clusters have mouse matches in which we assign aversion associated functions based on our survey of functional mouse experiments (Figure 4D-F, Extended Data Figure 5C, Supplementary Tables 12-13).

The human cluster ‘N4-148 Glu_4_NPFF_DBH AP’ expresses *GLP1R*, along with the nausea associated receptors *GFRAL* and *CASR*. This neuronal cluster matches three mouse clusters (N4-033, N4-039 and N4-040), where all three show conserved expression of *Glp1r*. Two clusters, N4-039 and N4-040 also co-express *Gfral* and *Casr*, and both were assigned appetite suppressing and aversive functions (Figure 4E).

The human cluster ‘N4-157 Glu_4_LMX1B_SLC6A2 AP’ also expresses *GLP1R*, with a subset of cells co-expressing *CALCR* and *RAMP3,* indicating that these neurons may respond to amylin. Notably, N4-157 corresponds to two distinct mouse clusters: N4-037, which co-expresses *Glp1r, Calcr,* and *Ramp3*, and, to a lesser extent, N4-036, which expresses *Glp1r* but not *Calcr*. This correspondence mirrors the heterogeneous *CALCR* expression observed within human cluster N4-157 (Figure 4C-E). Interestingly, N4-157 also expresses *GFRAL* in a subset of cells, however given that this cluster in only constituted by 94 cells, predominantly originating from one donor, the extent of *GFRAL* and *CALCR* co-expression in human likely requires further confirmation.

All three human GABAergic AP clusters express *GIPR* and *DRD2,* and two (N4-012 and N4-007) additionally present with expression of *NPY2R* and *GHSR*, indicating potential involvement in nausea and sickness behaviour^40,41^. Cluster N4-007 matches the canonical mouse *Gipr* AP cluster (N4-260) previously described^1,30,34^, which was assigned as aversion suppressing in mice due to expression of *Gipr*. *Gipr* expression in other matched mouse clusters is not fully conserved (Figure 4E), and these mouse clusters were not assigned any functional annotation due to lack of *Gipr* expression (Extended Data Figure 5C). The spatial mapping of human AP clusters and their mouse matches generally showed concordance across species (Extended Data Figure 9).

#### 13 NTS clusters express receptors targeted by anti-obesity therapeutics

In human we identified 13 L4 clusters in the NTS which express *GLP1R*, *GIPR*, *CALCR* or *MC4R* (Figure 5A). Two of these clusters co-express receptors: N4-135 co-expresses *GLP1R* and *MC4R,* and N4-142 expresses *GLP1R*, *CALCR* and *MC4R*. All other clusters only express a single drug target receptor (six *GIPR*, three *CALCR* and two *MC4R* expressing clusters; Figure 5A). While we found at least one matched mouse cluster for each human cell type, only four show conserved expression of at least one of the receptors, indicating that their expression is less well conserved in the NTS compared to the AP (Extended Data Figure 10A). We again used our analyses of functional mouse data to provide suggestions for human cluster function based on their conserved mouse equivalents (Extended Data Figure 5A-B).

**Figure 5:**
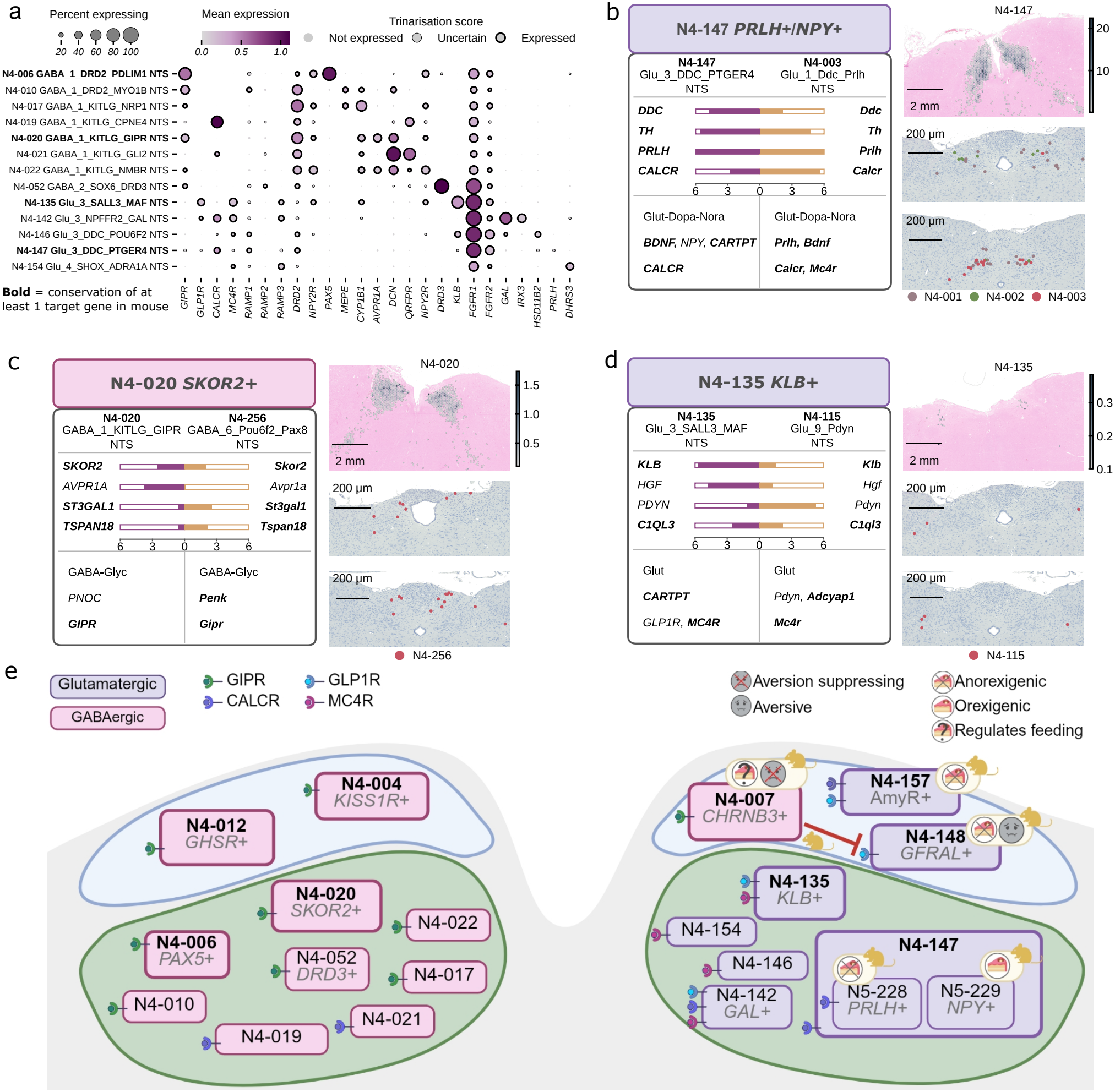
NTS populations expressing drug target receptors. **(A)** Dot plot showing expression of drug target receptors and marker genes in 13 L4 NTS-mapping clusters from human HINDMAP. Clusters highlighted in bold show conserved expression of at least one drug target receptor in at least one matched mouse cluster. Outline of dots represents trinarisation score. **(B-D)** Cluster overview cards showing properties of 3 human NTS clusters and their top matched mouse cluster. Top panel shows human (left) and mouse (right) cluster names. Below this shows the specificity scores of four marker genes, specificity capped at 6. Top two markers are selected from the human cluster, bottom two from the mouse cluster. Below this shows (1) the neurotransmitter properties of the cluster, (2) top neuropeptides, and (3) which drug target receptors are expressed. Genes are written in bold if expression is conserved. The coloured header matches the cluster cards to the diagram in (E). Next to each cluster card is the spatial mapping of human and all matched mouse clusters. Scale bars for human plots represent the abundance scores from cell2location. Scale bars max value is set to the 99.99 percentile value for each cluster, and min value is set to 0.1. **(E)** Diagram summarizing populations in the AP (blue) and NTS (green) expressing drug target receptors in human HINDMAP. Cluster IDs are in bold if expression of at least one receptor is conserved. Clusters described in the text are highlighted by a single marker gene. Mouse functions are assigned to matched human clusters. Cell types are expected in both hemispheres. Figure created with Biorender.com

Within clusters with conserved receptor expression, we identified *CALCR* NTS neurons (N4-147), with conserved expression of *CALCR* and of *DBH*, required for the production of noradrenaline (Figure 5B, Extended Data Figure 10A). One matched mouse cluster also presents with high *Prlh* and *Calcr* expression. These neurons have previously been described to suppress food intake under high-fat diet feeding conditions (Extended Data Figure 5A)^37^. Surprisingly, the other two matched mouse clusters express *Npy*, which is associated with increased food intake in mice^32^. When examining the human cluster at the L5 subtype level, we recapitulate this split into *NPY* and *PRLH*-expressing subsets, indicating that the grouping into one cluster is likely a result of a smaller number of cells sampled in the human data set (Extended Data Figure 10B). Across all drug target NTS clusters, this is the only one where we can link clear functional annotation from mouse experiments.

We further identify a GABAergic *SKOR2* and *PENK*-expressing cluster (N4-020) with conserved expression of *GIPR* (Figure 5C). We also observe *DRD2* expression in the human cluster, which could suggest a role in aversive or nausea behaviours, but do not find *Drd2* in the corresponding mouse cluster. We identify a second *GIPR* conserved cluster: N4-006, which matches mouse *Gipr* AP cluster N4-260 (Figure 4E). N4-135 is a human cluster characterized by expression of *HGF* and beta-klotho (*KLB*), and shows conserved expression of *MC4R* (Figure 5D). *Klb* expression is conserved in the mouse cluster as well, suggesting conserved melanocortin and FGF21 responsiveness. Interestingly, we find *GLP1R* co-expression with *MC4R* in the human, but not the mouse cluster, highlighting potential differences in the mechanism of action of GLP-1R agonists in the NTS.

The nine remaining human NTS clusters with expression of drug target receptors, do not show conserved expression of these receptors in mouse. These clusters include multiple GABAergic *GIPR*-expressing clusters in human HINDMAP, including cluster N4-052, which shows human specific expression of *GIPR* and *DRD3* (Figure 5A; Extended Data Figure 10A). Other examples of diverging expression include a Galanin (*GAL*) expressing cluster (N4-142), with a striking pattern of co-expression of *GLP1R*, *CALCR* and *MC4R* in humans but lack of expression of these receptors in any of the five matched mouse clusters (Extended Data Figure 10A). This cluster module shows conserved expression of *LEPR/Lepr* indicating potential roles in non-aversive satiation^32^, as well as the transcription factors *IRX3/Irx3*, *IRX5/Irx5* and *LMX1B/Lmx1b* (Extended Data Figure 10A). Additionally, we find a *PNOC* expressing GABAergic cluster (N4-019) which shows very strong expression of *CALCR* in human, but shows only low expression of RAMP genes (Extended Data Figure 10A). This cluster matches mouse cluster N4-242, which shows conserved expression of *Pnoc* and *Pou3f4* but no expression of *Calcr*. In fact, no mouse GABAergic cluster shows expression of *Calcr* in mouse HindMap, highlighting potential differences in calcitonin signalling across species (data not shown). Collectively, our findings demonstrate that neuronal populations in the AP show conserved expression of receptors targeted by current anti-obesity therapeutics, while the NTS shows a more diverging expression pattern, suggesting potential species-specific differences in the neural circuits recruited by these therapeutics and their downstream effects on feeding behaviour.

## Discussion

Here, we present comprehensive spatio-cellular atlases of both the human and mouse DVC and surrounding caudal brainstem. It is the first such human resource, providing much needed information on the molecular architecture of a brain region that expresses multiple therapeutic targets, in particular for most of the current anti-obesity drugs. Much of our detailed mechanistic understanding of the DVC in the caudal brainstem has, until recently, emerged from mouse neuroanatomical and functional studies. Our new resource bridges the gap by providing high-resolution transcriptomics-based spatial and cross-species mapping of human cell types.

From a mouse perspective, HindMap integrates and expands on other resources, thereby providing higher coverage and granularity of the mouse DVC, as evidenced by our analysis of the cellular composition of the DMX. In particular, our high-resolution spatial atlas provides a comprehensive mapping of molecularly defined neuronal cell types from the DVC along the rostro-caudal axis. We demonstrate in our comparison with previously published work on the spatial arrangement of the DVC^31^ that our data can recapitulate and extend high-quality *in-situ* based mapping without the need for selecting specific marker genes, which might not uniquely characterise specific cell types.

Mouse HindMap also enables us to integrate functional information on the regulation of metabolism and aversive behaviour with molecularly defined cell types. We demonstrate that some of the transgenic mouse line markers used in functional studies are in fact very broadly expressed, implying that not necessarily all populations targeted by a certain *Cre*-line (e.g. *Tac1*, or *Calb1*), can be linked with certainty to the studied effects. We tried to overcome this limitation by assigning functions only when multiple lines of evidence were pointing to a particular cell type. Future research will hopefully be able to resolve these questions further by utilising mouse HindMap to select more defined markers for cell types of interest.

When comparing the mouse and human atlases, we find broadly high conservation of both neuronal and non-neuronal populations. That being said, we did find species-specific clusters, predominantly in the mouse atlas, although these are likely due to higher sampling of regions outside the DVC. Crucially, despite the high cell type conservation, it is at the gene-level comparison that we find many divergent patterns of expression, especially with GPCRs.

Leveraging our integrated cross-species snRNAseq and spatial data, we took an in-depth look at ependymal and tanycyte-like cells, of which the latter have been previously shown to form a barrier between the AP and NTS at the *funiculus separans^42,43^*. Transcriptomically, brainstem tanycyte-like cells have been less studied than those of the hypothalamus^44,45^, however work profiling the mouse AP has suggested that tanycyte-like cells comprise one third of cells in the AP^1^. We identify transcriptomically and spatially distinct subpopulations of tanycyte-like cells lining the AP/NTS border in both human and mouse, but also throughout the AP in mouse, confirming and building upon previous histological findings^43^. In the hypothalamus, tanycytes have been implicated in several functions including control of feeding behaviour, glucose homeostasis, and seasonal rhythms^46^, however the exact role of these cell types in the DVC has yet to be uncovered. HINDMAP provides an opportunity to understand more about tanycyte-like cells and their functions as a barrier at the CVO.

We next turned our attention to the expression of therapeutically relevant target receptors in the DVC. First, we show that *GCGR* is not expressed in the DVC, based on our transcriptomic data, but we do observe some low-level expression in the surrounding medulla, in agreement with recently published work^47^. This is interesting given that retatrutide, a GLP1R/GIPR/GCGR triple-agonist, shows stronger weight loss effects than mono- or dual-agonists like semaglutide or tirzepatide^48^. It argues that the additional weight loss seen with this triple agonist is unlikely due to direct glucagon signalling in the DVC. Moreover, while we do identify four *GLP1R* and *GIPR* co-expressing populations in the medulla, we do not find any co-expression in the DVC. Taken together with what we previously reported in the hypothalamus^27^, it appears that the co-expression of *GLP1R* and *GIPR* in these metabolically relevant brain regions is rare in humans.

Previous work has suggested distinct functional roles of GLP-1R AP vs NTS neurons^6^, with AP GLP-1R neurons associated with aversion and NTS GLP-1R neurons implicated in satiety. We identify conserved *GLP1R*-, AmyR- and *GIPR*-expressing populations in the AP and find that almost all AP neurons expressing therapeutic targets are also implicated in nausea and aversion through expression of either *GFRAL* or *DRD2*. In particular, we show co-expression of *GFRAL* on *GLP1R* expressing neurons, similar to mouse, but also some *GFRAL* co-expression in neurons expressing *AmyR* and *GLP1R* in humans but not mouse. The co-expression of target receptors with nausea associated receptors potentially points to these neuronal populations driving drug side effects. In humans, the GDF15-GFRAL signalling pathway has been implicated in hyperemesis gravidarum^49,50^, and inhibition of GDF-15 mediated GFRAL signalling has been shown to reduce cancer cachexia in mice^51^, and humans^17^, providing further evidence of their involvement in sickness behaviour.

Mouse studies have shown that GABAergic AP neurons form local circuits^34^, and that *Gipr* AP neurons directly synapse onto *Gfral* nausea neurons, inhibiting their activity, thereby further modulating nausea. In human HINDMAP we observe partial overlap of *DRD2*, *NPY2R* and *GHSR* expression in GABAergic *GIPR*-expressing AP neurons. Given the evidence of all four signalling pathways’ involvement in modulating nausea and emesis in humans or mice^40,41,52^, combined with the transcriptomic evidence of co-expression of these receptors on subsets of the same AP GABAergic neurons, it is possible that agonism/antagonism of these different receptors modulates activity of AP glutamatergic nausea neurons. The matched mouse clusters only partially recapitulate this receptor expression pattern, indicating that while the neurocircuit is present and likely involved in similar functions, there could be differences in the responses between humans and mice. This is further emphasized by strong *NPY* expression in human cluster N4-007 but not the matched mouse cluster (N4-260).

Contrary to the AP, in the NTS many clusters show divergent expression of drug target receptors between species, suggesting differences in signalling pathways involved in metabolic processes. In particular, we identify a *GLP1R*/*MC4R*/*CALCR* co-expressing cluster, with no conservation of any target receptor in the matched mouse clusters. Interestingly, this cluster is characterized by expression of *IRX3*/*Irx3* in both species, a gene that has been previously linked to obesity through its interaction with the *FTO* locus^53^. The human NTS cluster N4-147 shows conserved expression of *CALCR*, *PRLH* and *DBH*, and we could use the matched mouse clusters to further delineate functional subsets mediating opposing effects on food intake. Interestingly, we observe expression of *RAMP1* and (albeit low) *RAMP3* in the human cluster, but no *Ramp* gene expression in mouse. In a recent cross-species atlas of the DVC containing data from rat, mouse and non-human primate, similar CALCR/PRLH neurons did not express any *RAMP* genes in any of these species, potentially suggesting different effects of amylin analogues on this circuit in humans^21^.

When investigating local sources of the agonists of these receptors in the caudal brainstem, we identify two spatially distinct populations of *GCG* neurons. Given its short half-life (∼2 mins), it is unlikely that significant levels of native gut-derived GLP-1 will signal to the brain beyond the CVOs, making these *GCG* neurons very interesting because as far as we know, they are the brain’s main source of GLP-1, with a local GLP-1 source within the olfactory bulb not projecting outside this region^54^. Thus, further characterisation can provide us more information about the physiological role of GLP-1 signalling in the brain. In contrast, we have not been able to identify a local source of GIP in the brain, with no identifiable GIP-Cre reporting in the mouse CNS^9^. We also do not see *GIP* expressing clusters in HINDMAP, nor can we identify a population of IAPP (amylin) expressing cells.

Taken together, HINDMAP allows us to study human DVC neurons at unprecedented resolution, however at the same time, it is still limited to a small number of donors, which, in combination with the remarkable heterogeneity of neuronal cell types means that we could still improve cluster definition with better cell sampling. Without sampling from a larger number of donors, we are also not able to reliably study inter-individual variation and how e.g. sex, age or obesity affect the transcriptomic landscape of the DVC. These questions will be left for future studies with additional samples.

With the present HINDMAP, we provide a spatio-cellular reference atlas of the human caudal brainstem and the DVC that defines the taxonomy of existing cell types and allows us to map their location. Our tight integration with an in parallel generated mouse atlas opens new avenues for understanding the mechanisms of drug action and suitability of pre-clinical mouse models.

## Methods

### Human Post-Mortem Tissue Preparation

Human medulla samples were obtained from the South West Dementia Brain Bank (University of Bristol), and the Multiple Sclerosis and Parkinson’s Tissue Bank (Imperial College London), part of the UK Brain Banks Network. Samples were released under each bank’s ethical approval as a Research Tissue Bank (South West Dementia Brain Bank, REC 23/SW/0023; Imperial, REC 18/WA/0238) and material transfer agreements with the University of Cambridge. All donations were made with consent or authorisation for research under the Human Tissue Act 2004 or the Human Tissue (Scotland) Act 2006. Frozen samples came from donors with no clinical history of dementia or other neurodegenerative disease and no significant neuropathology in the medulla, and the location of each block in the medulla was confirmed on Haematoxylin & Eosin (H&E) stained sections by a consultant histopathologist. The FFPE whole medulla samples were obtained from Edinburgh Brain and Tissue Bank. The research protocol covering the FFPE samples has been approved by The Danish Research Council (VEK), #H-17014257.

For paired snRNAseq and Visium/VisiumHD ST, frozen unfixed blocks of post-mortem hemi-medulla samples were sourced from adult donors with BMI ranging 19 to 26 kg m^-2^ and had no significant neuropathology. Blocks were cryosectioned using a cryostat (Leica; temperature set to -15°C) throughout using a modular approach, taking five 10µm thick sections and mounting onto positively charged microscope slides, followed by three 150µm thick sections. A region containing the DVC was macrodissected from the 150µm sections and stored at -80°C. A single 10µm section from each module was stained using H&E to determine location in the medulla, and informed which thin and thick samples should be utilised in ST and snRNAseq experiments respectively. A total of six donors (5 male, age >50y, BMI <30) were used for snRNAseq and four donors (3 male, age >50y, BMI<30) were used for ST, three of which were used in both protocols.

For Visium ST on whole medulla, formaldehyde-fixed paraffin-embedded (FFPE) post-mortem human brain samples covering the caudal medulla were sourced from adult donors (n=5, representing both genders, age >50y, BMI<30). Selection of samples and areas to include in ST analyses were based on anatomical landmarks using Luxol fast blue/haematoxylin-eosin staining of myelinated fibres and cell bodies.

### Nuclei Isolation (human)

Thick sections from the same donor were pooled together into one-to-four tissue sample pools per donor and processed for snRNAseq.

For nine tissue samples, the following nucleus dissociation protocol, adapted from^55^ (dx.doi.org/10.17504/protocols.io.5qpvok1exl4o/v1) was used. Tissue was homogenized in a 15mL dounce homogenizer containing 7mL homogenization buffer (0.1mM DTT (Sigma 646463), 1X cOmplete EDTA-free protease inhibitor solution (Roche 11873580001), 0.1% Triton X-100 solution (Sigma T8787), 0.2U/uL RNase inhibitor (Ambion, AM2684) in nuclei isolation media [0.25M sucrose (Sigma 84097) 10 mM Tris buffer pH8.0 (Ambion AM9855G), 25 mM KCl (Ambion AM9640G), 5 mM MgCl_2_ (Ambion, AM9530G) in nuclease free water (Ambion AM9930)]), using 10 strokes with pestle A, and 20 strokes pestle B. Homogenate was transferred to a 15 mL falcon tube through a 70 μm cell strainer. Dounce was rinsed with a further 5 mL homogenization buffer which was additionally transferred to the falcon tube. Homogenate was centrifuged at 900xg for 10 minutes at 4°C in swinging buckets. Supernatant was removed and pellet was gently resuspended in equal parts blocking buffer (1X PBS pH 7.4 (Invitrogen AM9624), 3% BSA solution (Merck) and 0.2U/uL RNase Inhibitor) and 42% iodixanol (42% Optiprep (Sigma D1556) in Iodixanol Dilution Medium (250mM sucrose, 83 mM KCl, 17 mM MgCl_2_, 33mM Tris Buffer pH 8.0) at a final volume of 1-4mL). Sample was layered on top of an equal volume of 25% Iodixanol solution in several 2mL microcentrifuge tubes. Tubes were centrifuged at 8000xg for 15 minutes at 4°C to separate myelin from isolated nuclei. Supernatant and debris were removed, and the pellet was resuspended in 200uL blocking buffer containing anti-NeuN PE (dilution 1:500, Mili-Mark Anti-NeuN-PE antibody, clone A60: Merck, FCMAB317PE) and DRAQ5 (dilution 1:1000, BioStatus, DR50200) and incubated in the dark on ice for 30 minutes. Samples were then centrifuged once more at 400xg for 5 minutes, and pellet was resuspended in 0.5 mL blocking buffer.

For three tissue samples, the following nucleus dissociation protocol adapted from^56^ (dx.doi.org/10.17504/protocols.io.y6rfzd6) was used. As above, tissue was homogenized in 7mL homogenization buffer in a 15 mL dounce homogenizer (10 strokes pestle A and 20 strokes pestle B) and homogenate was passed through a 70μm cell strainer, followed by a 30μm cell strainer. Samples were centrifuged at 900xg for 10 minutes at 4°C as above and subsequently supernatant was removed. Pellet was resuspended in 3mL blocking buffer and 30μL Myelin Removal Beads (II, human, mouse, rat, Miltenyl Biotec 130-096-733) and incubated at 4°C for 15 minutes. A further 3mL blocking buffer was added and mixed, then the sample was centrifuged at 300xg for 5 minutes at 4°C in swinging buckets. Supernatant was removed and the sample was resuspended in 3mL blocking buffer, then placed on a magnetic stand and incubated at 4°C for 15 minutes. Supernatant was removed and added to a fresh cold tube along with anti-NeuN PE antibody (dilution 1:500) and DRAQ5 (dilution 1:1000) and incubated on ice in the dark for 30 minutes. Samples were then centrifuged at 400xg for 5 minutes and the pellet was resuspended in 2mL blocking buffer.

For one tissue sample, the following nucleus dissociation protocol was used adapted from^27^. As above, tissue was homogenized in 7mL a homogenization buffer (0.1mM DTT, 0.1% Tween-20 10% (Thermo Fisher Scientific 28320), 0.4U/ul Protector RNase inhibitor (Roche), 0.25M sucrose (Sigma 84097) 20 mM Tris buffer pH8.0 (Ambion AM9855G), 25 mM KCl (Ambion AM9640G), 5 mM MgCl_2_ (Ambion AM9530G), 0.9% BSA in nuclease free water (Ambion AM9930)) in a 15 mL dounce homogenizer (10 strokes pestle A and 20 strokes pestle B) and homogenate was passed through a 70μm cell strainer. Gross homogenate was centrifuged at 600xg in a pre-cooled centrifuge for 5 minutes. Supernatant was removed but leaving 4mL still in the tube. Tube was topped up to 7mL with more homogenization buffer, and 3.5mL of 60% Optiprep was added and sample was pipette mixed. Sample was split into 9 x 1.5 mL tubes and was centrifuged at 13,600xg for 20 minutes at 4°C. Pellets were removed from each tube and added to a 1.5mL tube containing 500 μL wash buffer (1X PBS in 1.9% BSA and 0.4U/uL Protector RNAsin) and topping up the tube to make final volume 1mL. As per above protocols, dissociated nuclei were stained in DRAQ5 (1:500) and Anti-NeuN-PE (1:500) antibody for 30 minutes on ice in the dark. After this, samples were centrifuged at 400xg for 5 minutes at 4°C. Pellets were resuspended in 900 uL wash buffer.

### Fluorescence Activated Nuclei Sorting (FANS) (human)

Samples were sorted, gating according to size and complexity, sorting for either DRAQ5+, DRAQ5+/PE+, or DRAQ5+/PE- gates on a BD Influx Cell Sorter (BD Biosciences, USA) to sort for singlets, neuronal singlets, or non-neuronal singlets respectively. An overview of which samples were processed with each nuclei isolation protocol and sorted with each gating can be found in Supplementary Table 1).

### snRNAseq (human)

snRNAseq libraries were generated according to the 10X Genomics Chromium GEM-X Single Cell 3’ Reagent Kits v4 user guide (CG000731 Revision A; 28 lanes from 9 tissue samples) or Chromium Next GEM Single Cell 3’ Reagent Kits v3.1 (Dual Index) (CG000315 Rev F, 8 lanes from 4 tissue samples). Multiple lanes on each chip were used per tissue sample processed. cDNA amplification was run for 18 (GEM-X) or 19 (Next GEM) cycles. Paired-end sequencing was performed using an Illumina NovaSeq-X (CA, USA, read 1: 28 bp and read 2: 91 bp) at the CRUK Sequencing and Genomics Facilities (Cambridge, UK).

### Visium and VisiumHD Spatial Transcriptomics (human)

Unfixed frozen hemi-medulla 10µm sections from the same donors used for snRNAseq were processed for Visium and/or VisiumHD spatial transcriptomics, following the standardized protocols (Visium: Visium CytAssist Spatial Gene Expression for Fresh Frozen – Methanol Fixation, H&E Staining, Imaging & Destaining CG000614 Rev A; Visium CytAssist Spatial Gene Expression Reagent Kits User Guide CG000495 Rev E/F. VisiumHD: VisiumHD Fresh Frozen Tissue Preparation Handbook CG000763 Rev A, Visium HD Spatial gene Expression Reagent Kits User Guide CG000685 Revision A). Images of the H&E stained tissue sections were taken using a Zeiss AxioScan Z1 at 10X magnification for Visium and 20X magnification for VisiumHD sections. Paired end sequencing was performed using an Illumina NovaSeq-X (read 1: 43 bp, read 2: 50 bp). For Visium of whole medulla FFPE sections, 10X Visium ST was carried out as in^27^.

### Mouse Work & Sample Preparation

All animal procedures were conducted in accordance with the UK Animals (Scientific Procedures) Act 1986, as amended by the Animals (Scientific Procedures) Act 1986 Amendment Regulations 2012, under Home Office licence [PP9917386], following ethical review by the University of Cambridge Animal Welfare and Ethical Review Body (AWERB). Mice were obtained from Charles River Laboratories (UK) and maintained on a 12 h light/dark cycle at 22°C, group housed with ad libitum access to food and water.

For snRNAseq, 15 male C57BL/6J mice, aged 6 weeks, were fed standard chow and 10 male C57BL/6J mice, aged 6 weeks were fed a 60% kcal high-fat diet (D12492; Research Diets) for 14 weeks. At 20 weeks of age, mice were euthanized by cervical dislocation (Schedule 1). The dorsal vagal complex (DVC) was rapidly dissected, snap-frozen on dry ice and stored at −80 °C until use.

For VisiumHD ST experiments, six 16-week-old GIP-cre +/- NuTRAP +/- mice (3 male) on a C57Bl6/J background were anaesthetized and transcardially perfused with saline followed by 4% paraformaldehyde (PFA). The brains were dissected and post-fixed in 4% PFA overnight. After fixation, a coronal cut was performed, separating the forebrain from the hindbrain, and the hindbrain was formalin-fixed paraffin-embedded (FFPE) using a Sakura VIP6 Tissue processor, and embedded into wax blocks using a Thermo HistoStar embedding centre, embedding 3 brains per block.

### Nucleus Dissociation and snRNAseq (mouse)

Nucleus dissociation of mouse tissues was performed as previously described^22^. DVC dissections from 5 mice from the same feeding condition were pooled to yield one normal chow and two high fat diet samples. Samples were homogenized using a 2mL dounce homogenizer in 1mL homogenisation buffer (250mM sucrose, 25mM KCl, 5mM MgCl_2_, 10mM Tris buffer pH 8.0, 100µM DTT, 0.1% (v/v) Triton X-100, 2X Protease Inhibitor, and 0.4U/µL RNase Inhibitor in nuclease free water) containing 1µL/mL 5mM DRAQ5 (Biostatus, UK) using 10 strokes with pestle A and 10 strokes with pestle B. Gross homogenates were transferred to 1.5mL tubes and centrifuged at 900xg for 10 minutes at 4°C. Pellets were resuspend in 450µL wash buffer (PBS with 1% BSA and 0.4U/µL RNase Inhibitor) and mixed with 450µL 50% Iodixanol (250mM sucrose, 150mM KCl, 30mM MgCl_2,_ 10mM Tris buffer pH 8.0, and 50% Optiprep in nuclease free water) and layered on top of 450µL 29% Iodixanol. Samples were centrifuged at 13,500xg for 20 minutes at 4°C. Nuclear pellets were resuspended in wash buffer and strained through a 40µM cell strainer for FANS on a BD Influx Cell Sorter (BD Biosciences, USA), gating according to FSC and SSC, and fluorescence at 647/670 nm to detect DRAQ5+ singlets.

Sequencing libraries were generated using the 10X Genomics Chromium Single-Cell 3’ Reagent kits (Pleasanton, CA, USA) following the provided protocol (Chromium Next GEM Single Cell 3’ Reagent Kits v3.1 (Dual Index) CG000315 Rev F), amplifying cDNA for 19 cycles. Paired-end sequencing was performed using an Illumina NovaSeq-X (CA, USA, read 1: 28 bp and read 2: 91 bp) at the CRUK Sequencing and Genomics Facilities (Cambridge, UK).

### Mouse VisiumHD Spatial Transcriptomics

Tissue sections from FFPE blocks containing three separate mouse brainstems were sectioned on a microtome (Leica) at 5 µM and mounted onto positively charged slides. VisiumHD spatial transcriptomics libraries were generated following the published protocols (Visium HD Spatial Gene Expression Reagent Kits User Guide - CG000685 Rev B). Paired-end sequencing was performed using an Illumina NovaSeq-X (CA, USA, read 1: 43 bp and read 2: 50bp) at the CRUK Sequencing and Genomics Facilities (Cambridge, UK).

### Mouse and Human snRNAseq Atlas generation

Per species snRNAseq atlases were generated separately, utilising the HypoMap3D pipeline^26^ to generate independently explorable datasets. For each step in the pipeline, a brief explanation is provided, and different settings/parameters used per species are stated.

#### Dataset Download and Sequence Alignment

For human HINDMAP, we additionally downloaded fastq files from^18^ which contained the regions ‘MoRF-MoEN’ or ‘MoAN’, resulting in the addition of a total of nine samples, from three donors. Internally generated and publicly available raw sequencing data were aligned to refdata-gex-GRCh38-2024-A (Ensembl release 109 from 10X Genomics) using CellRanger v9.0.1.

For mouse HindMap, a full list of included datasets^3,19,22,23,30,35,57–62^ as well as accession numbers can be found in Supplementary Table 5. Raw fastq files were downloaded from SRA/NeMO archive. Depending on the chemistry, CellRanger v7.2.0 (10x Genomics) or STARsolo v2.7.10a^63^ was used to align data to the GRCm39 reference genome (Ensembl version 110), as implemented in the HypoMap3D pipeline. Gene *Gm28040* was removed from the reference due to a multi-mapping problem between *Gm28040* and *Kiss1*.

#### Quality Control

Cell calling was performed using CellBender v0.3.0^64^, using default settings and inputting expected cell counts derived from CellRanger or STARsolo outputs. If the output report of CellBender suggested rerunning with reduced learning rate then this was halved and repeated until no flags appeared on the output report.

When generating the mouse atlas, cells/nuclei were removed if they had less than 500-800 genes per nucleus, 800-1200 counts per nucleus, or more than 5-10% mitochondrial counts, with exact thresholds being defined per dataset by manually inspecting the data quality (see Supplementary Table 7 for exact thresholds per dataset). For the human atlas, data from both labs were inspected, and thresholds of 500 genes per nucleus, 1000 counts per nucleus and 5% mitochondrial counts were set on all samples.

SOLO^65^ was used for doublet detection. For each species, we trained an scVI model, generating a joint embedding space and used this embedding to perform doublet detection with SOLO independently for each sample. After doublets were identified and flagged for removal, the datasets were Leiden clustered at a high resolution (resolution = 100), and clusters with more than 25% doublets were also removed.

#### Removing Non-Medulla Cells from Mouse HindMap

The mouse dataset was re-integrated using scVI using ‘Sample’ as a batch key, and class labels from the Allen Brain Cell atlas were propagated to other cells within the dataset using the HypoMap3D pipeline function ‘propagate_labels_within_dataset’, which transfers labels based on distance-weighted neighbourhood connectivities. Neuronal cells which were labelled as neuronal classes that were not MY (medulla), and any cell which had a propagated label confidence score of <0.5 was removed from the dataset. Subsequently, ABC subclass labels were propagated in the same way, and cells that were labelled ’250 CBN Neurod2 Pvalb Glut’, or ’295 CBN Dmbx1 Gaba’ were additionally removed. The atlas was further inspected at this stage and a large group of low-quality cells was identified by clustering the data and removing clusters with low mean genes/nucleus per cluster.

#### scVI Integration

Highly variable genes (HVGs) were calculated using the pp.highly_variable_genes function from the scanpy package^66^ using the seurat_v3 flavour, span =1, and ‘Sample’ as batch key. For both species separately, we calculate 3000 HVGs using the whole dataset, and a separate 1500 HVGs from just the neuronal cells to better capture neuronal heterogeneity. Genes were excluded from HVG selection if they were sex-specific, noise sensitive, immediate early genes, ribosomal or mitochondrial genes^67^.

For each species’ dataset an scVI model^68^ was trained using the following hyperparameters: 4 layers, 400 epochs, 1024 batch size and 512 hidden layers, 4500 HVGs and 45 latent variables with ‘Sample’ as the batch key.

#### Clustering

We first split the datasets into cell type classes, by assigning a cell type to each cell using scanpy’s ‘tl.score_genes’ function, using gene lists for each cell type, curated when generating the initial HypoMap^25^. The data were then clustered (resolution = 1), and each cluster was assigned the cell type identity corresponding to the highest proportion of cells within that cluster, resulting in the class annotations: Astro-Epen, Oligo-OPC, Vascular, Immune, and MY Glut and MY GABA, following the Allen Brain Cell atlas classes^19^.

Hierarchical cell type consensus-clustering was performed according to the HypoMap3D pipeline^26,69^ at a further 4 levels starting from the L1 classes already defined. We used the following pruning parameters: clusters must have a minimum of 100 cells for mouse; 50 cells for human, paired clusters must have at least two overlapping samples, and at least 30 marker genes in both directions with a p-value < 0.001 and specificity >0.2. At level 5 clustering, the marker gene requirement was set to 30 genes in any direction.

#### Marker Gene Detection

Marker genes were calculated on counts normalized to 10,000, at each clustering level on neurons and non-neurons separately comparing each cluster to the rest of the data (OneVsAll), and to its sibling clusters (OneVsSisters) using a stratified Wilcoxon test approach from HypoMap3D^26,70^.

#### Cluster Annotation

For both datasets, cluster IDs were generated for each level. The prefix ‘N’ or ‘NN’ denotes whether a cluster is neuronal or non-neuronal respectively, and the first number denotes the clustering level (1-5). To generate independent IDs, cluster centroids were calculated from one dimension of UMAP coordinates and IDs were given to each cluster based on the order of these centroids, in a hierarchically constrained manner.

At each level a cluster name was given, which was appended to previous names. At level 1, neuronal classes were assigned Glut or GABA, and non-neuronal cells were named with their class annotation. At level 2, neuronal clusters were appended with a number (e.g., Glu_1), while non-neuronal clusters were assigned a cell type annotation. At level 3, neuronal clusters were appended with a top OneVsAll marker gene, prioritizing informative transcription factors, neuropeptides, receptors, and neurotransmitter related genes. Non-neurons were appended with a marker gene, or annotated with a cell type name where possible. At level 4, neuronal clusters were appended with a top OneVsSisters marker gene, and non-neurons were appended with a number. Finally at level 5 neurons were appended with a number.

#### Visualisation and Gene Expression

Data was visualized through calculation of UMAP dimensions (spread = 1, min_dist = 0.15 for mouse and 0.25 for human) from the scVI embedding space, constructing a kNN graph using 15 nearest neighbours. Gene expression was visualized in figures as log1p normalized counts (normalized to 10,000).

### Spatial Transcriptomics Data Processing

The following steps were used to process human Visium samples (total of 19 sections from 9 donors) and human and mouse VisiumHD samples (total of 5 sections from 2 donors and 18 sections respectively). After processing and filtering 18,085 genes were covered in human Visium samples, 15,773 in human VisiumHD and 15,619 in mouse VisiumHD.

#### Alignment of Visium and VisiumHD ST

High resolution microscope images and CytAssist images were aligned using the 10x Genomics Loupe Browser (v8.1.2). Space Ranger (10x Genomics, v4.0.1) was used to align sequenced reads to reference genomes (GRCh38 for human and GRCm38 (mm10) for mouse)) and spatial images.

#### Cell Segmentation (VisiumHD)

For mouse VisiumHD data, cell segmentation was performed using StarDist^71^ (prob_thresh = 0.1, nms_thresh = 0.6) on the H&E stained images. bin2cell^72^ was used to combine 2µm bins covering the same cell and discard bins outside of cells. For human VisiumHD samples, data was segmented into cells based on transcript density, due to H&E staining quality being low. Transcript density was translated into an image using bin2cell’s grid_image function setting smoothing to sigma=3. StarDist’s 2D_versatile_fluo model was applied to the resulting image (prob_thresh = 0.05, nms_thresh = 0.5).

#### Filtering

VisiumHD spatial cells were filtered to contain at least 150 counts and 70 genes. Additionally, only cells of biologically reasonable size (15-400 bins for mouse and 10-400 bins for human) were retained. Visium spots were filtered to contain at least 5 log1p total counts. After filtering, the human Visium dataset consisted of 175,950 spots, with a median of 1744 genes and 3200 counts detected per spot. The human VisiumHD dataset consisted of 71,463 segmented cells with a median of 546 detected genes per cell and 704 counts per cell. The mouse VisiumHD dataset consisted of a total of 311,793 segmented cells, with a median number of 724 genes per cell and 881 counts per cell.

#### Addition of Publicly Available Mouse MERFISH Data

We included coronal sections from the Zhuang-ABCA-1 MERFISH dataset due to this dataset having a large number of cells annotated as DVC by CCF alignment. The Zhuang-ABCA-1 MERFISH dataset, included in the Allen Brain Cell Atlas^20^, was loaded using the abc_atlas_access python package v1.3.1. Transcriptional data spans a 1,122 gene panel^20^. Leveraging its CCF alignment, only slices containing the DVC regions AP, NTS or DMX were selected and filtered to exclude cerebellum regions (CB, arb, CBX, VERM, HEM, MBsen, grey, UVU, COPY, NOD) and cells without a region assignment. In total, 76,354 cells from 12 slices were included, referred to as MERFISH cells here.

#### Label Transfer to VisiumHD Cells using MapMyCells (MMC)

Cluster labels (levels 1-4) from the mouse and human snRNAseq atlases were transferred to the respective spatial cells using MapMyCells (MMC), the Allen Institutes published framework for marker expression based mapping of e.g. ST datasets to reference atlases^73^. The reference creation step was run using the snRNAseq atlases, subset to 4,500 spatial HVGs. Spatial HVGs were retrieved using scanpy’s pp.highly_variable_genes, flavor="seurat_v3” and span = 1, on all spatial cells, with ‘slice’ as batch. The created reference was also applied to label MERFISH cells after confirming that 763 (68%) of genes present in the MERFISH gene panel were covered in the spatial HVGs. To filter out low quality cells after transferring labels with MMC, the QC metric “bootstrapping probability”, which describes the share of iterations in which a given cell was assigned its majority label was used. Bootstrapping probabilities of level 1–3 were combined by multiplication to reflect the hierarchical mapping process, and labels with a combined bootstrapping probability <0.2 were excluded.

#### Spot Deconvolution (Visium)

Visium spots were deconvoluted using cell2location^74^. The cell type signature model was trained on the fully clustered human snRNAseq data, additionally filtered for genes expressed in at least 5 cells. 250 training epochs were performed, and effects of the covariates for donors, age, sex and applied lab protocols (’Anonymous_ID’, ’Chemistry’, ’Age’, ’Sex’, ’Dissociation_protocol’, ’lab’, ’Sort’) were accounted for. This model was trained separately on clustering levels 1-4. Subsequently, the cell2location model was trained for 30,000 epochs on cell type signatures and Visium data, using only genes present in both modalities, in batches of 20,000 Visium spots per run. Hyperparameters were set to three cells expected per spot and detection alpha = 20.

#### Anatomical Mapping of Spatial Cells

To map mouse spatial cells to anatomical regions, standardized spatial coordinates and anatomical regions were retrieved by landmark-based manual registration of H&E stained tissue images to the CCFv3^29^, using the ABBA plugin (v0.11.1)^75^ within the Fiji environment (v2.16). Provided anatomical regions were grouped into anatomical domains as shown in Extended Data Figure 4B.

For human ST data, anatomical regions were determined through clustering of combined Visium and Visium HD data. Spots / cells were integrated into a shared embedding by training an scVI model (4 hidden layers with 512 nodes each, using 4,500 HVGs and ‘slide’ as batch_key). First, the integrated data was Leiden clustered (resolution = 0.2) using scanpys ‘igraph’ option, on a KNN graph constructed from the scVI embeddings (15 nearest neighbours). This divided the dataset into 7 distinct clusters, one of which overlapped with *PHOX2B* and *GFRAL* expression as well as a region co-expressing *PHOX2B* and *CHAT*, suggesting this cluster represented the DVC. The DVC cluster was then re-clustered (resolution = 0.2) on a newly generated KNN graph, which further divided it into 4 subclusters. We were able to annotate each of these subclusters as ‘AP’, ‘NTS’, ‘DMX’ and ‘Vent’ (ventricle) based on marker gene expression, as well as their location on tissue sections. We investigated the remaining clusters from the initial clustering of the whole dataset and identified one cluster as cells/spots from the hypoglossal nucleus (‘XII’). All other clusters were annotated as medulla (‘MY’). To improve coverage of anatomical regions, we performed smoothing of clusters based on spatially neighbouring cells/spots. Briefly, a spatial KNN graph was constructed using distances between cell/spot coordinates per section. For each cell/spot, the proportion of neighbouring cells assigned to a different cluster was calculated. If this proportion exceeded 0.25 then the cell/spot was reassigned to the label of the most frequently appearing label in its neighbours. MY (medulla) label assignment was down-weighted, prioritising DVC associated labels during smoothing to improve the boundaries of region annotation visually across sections.

### Mouse Region Enrichment Analysis

Anatomical region enrichment analysis of neuronal snRNAseq clusters was performed at L3 and L4. First, contingency matrices of spatial cells (VisiumHD and MERFISH based) for each combination of cluster and anatomical region were constructed separately for each tissue slice, and odds ratios (OR) were calculated as done previously^21^. In the OR calculation, Haldane’s correction was applied to prevent zero-denominators and resulting ORs were log-transformed. An OR null distribution with mean µ_null_ and standard deviation *ς*_null_ was determined via 1,000 iterations of OR calculation with randomly permuted cluster labels. Enrichment z-scores per slice were defined as:

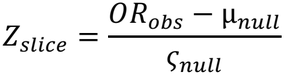

Z-scores obtained in this fashion for each slice - cluster - region combination were integrated across slices using Stouffer’s formula^76^. In the following, z-score refers to this slice integrated z-score. To test enrichments for statistical significance, p-values were calculated from the standard normal cumulative distribution function of z-scores using scipy.stats.norm.cdf() and Benjamini-Hochberg adjusted for multiple hypothesis testing. Clusters were defined as enriched in all regions with a significant enrichment (adjusted p-value < 0.05) and defined as mapped to the region for which they showed the highest z-score.

#### Human Region Enrichment Analysis

Region enrichment analysis was performed separately on L3 and L4 neuronal clusters to assign a region annotation (when possible). Region enrichment analysis on labels transferred to human VisiumHD spatial cells and estimated abundance values at human Visium spots was performed through a combined approach, utilising the region annotation of cells/spots generated as above. First, OR based region enrichment analysis was performed on VisiumHD spatial cells (see Mouse Region Enrichment Analysis section), generating a p-value and global z-score for each cluster-region pair. Region assignments where clusters with less than 20 cells assigned labels in the spatial data were removed.

For Visium data, we filtered abundance values below the global 75^th^ (L3) or 85^th^ (L4) percentile (calculated across all spots and clusters) to 0. For each cluster, the top 1% of spots ranked by abundance were selected and their abundance values summed per region. Clusters with 0 abundance in more than 50% of their selected spots were excluded from region enrichment analysis due to low-quality mapping, and region assignments with abundance sum less than 50 were also excluded.

For each method, only the top 3 regions assigned per cluster were retained. Region assignment scores were converted to percentile ranks across all cluster-region assignments within each method. A mean weighted percentile rank (with weights of 1, 0.5 and 0.25 assigned to the first, second and third ranked regions) was calculated across methods for each cluster region pair for final region assignment.

A five-level confidence score was assigned to each human region assignment:

| Score | Requirements |
|---|---|
| 5 | Combined top region = Visium 1<sup>st</sup> or 2<sup>nd</sup> ranked region<br>Combined top region = VisiumHD 1<sup>st</sup> or 2<sup>nd</sup> ranked region<br>Combined top region = top region from one matched mouse cluster |
| 4 | Combined top region = Visium 1<sup>st</sup> or 2<sup>nd</sup> ranked region<br>Combined top region = VisiumHD 1<sup>st</sup> or 2<sup>nd</sup> ranked region |
| 3 | Combined top region = Visium 1<sup>st</sup> ranked region<br>Combined top region = top region from one matched mouse cluster |
| 2 | Combined top region = VisiumHD 1<sup>st</sup> ranked region<br>Combined top region = top region from one matched mouse cluster |
| 1 | Combined top region = Visium or VisiumHD 1<sup>st</sup> ranked region, but did not match the mouse cluster region |

We scored cell2location assignments higher than MMC due to the larger number of tissue samples in the Visium dataset.

#### Assignment of Region Annotation to snRNAseq Cluster Names

For mouse HindMap, if the top significant region assignment for a L3 or L4 cluster had a z-score greater than 5, then this region label was added to the cluster name. For human HINDMAP, if the top region assignment for a L3 or L4 cluster had a confidence score greater than 1, then this region was added to the cluster name. L2 subclasses were annotated with a domain assignment based on the majority domain assignment of its L3 children. For clusters without a region assignment, the parent’s regional label was propagated.

### Cross-species Comparison

Cross species integration was performed on mouse and human subsets of neurons and non-neurons separately. Gene matching, integration, and cluster matching was performed similar to^27^. Homologous genes were identified using Ensembl v.113. Genes in 1-to-many relationships were pruned to retain the match with the highest sequence homology, resulting in a final homologous gene set of 17,095, and both species datasets were subset to this gene set. Highly variable genes (HVGs) were selected per species using flavor = ‘seurat_v3’, and ‘Sample’ as the batch key, and the intersection of HVGs across species was taken for the final HVG list. Again, genes corresponding to sex-specific, retro-virus-induced, noise-sensitive or immediate early genes, as well as ribosomal or mitochondrial genes were excluded from being candidate HVGs^67^.

For neurons, 4000 HVGs were identified per species, resulting in a final list of 2716 shared HVGs, and for non-neurons, 2000 HVGs were identified per species, resulting in a final list of 1231 shared HVGs. These gene sets were used as input to two separate scVI models (neurons, and non-neurons) to obtain an integrated embedding including both species, generating separate embedding for neurons and non-neurons. The following parameters were used for both models: n_hidden = 512, n_layers = 4, n_latent = 45, dispersion = ‘gene-batch’, gene_likelihood = ‘zinb’, max_epochs = 400, batch_size = 1024. For visualisation, UMAP coordinates were calculated using a kNN graph with 40 nearest neighbours.

To match clusters across species, cluster embedding centroids were calculated by taking the mean embedding values for each cluster (L4 for neurons and L3 for non-neurons), per species. Embedding centroids for each cluster were correlated (Pearson) against embedding centroids of all other clusters in the other species. Next, a bipartite graph with edges weighted by adjusted Pearson correlation of cluster centroids across species was generated. For each cluster, only the edge with the highest weight was retained and additionally edges with low Pearson’s r (raw Pearson r <0.65 for neurons and non-neurons, adjusted correlation <2.5 as an additional filter for neurons) were removed to reduce cross-species matches of poorly correlated clusters. Many-to-many matches were retained, if clusters from the same species belonged to the same parent cluster. If this rule was violated, then all support edges were added back to the module to gain additional information about cluster similarity, and the average adjusted correlation score was calculated for parent-to-parent subsets. Edges that were not part of the parent-to-parent subset with the highest average similarity were pruned away individually starting with the edge with the lowest adjusted similarity score. This pruning strategy was iterated until the many-to-many module did not violate the same parent cluster rule, or until the module was no longer a many-to-many match type. Using this approach, 23/30 many-to-many modules had at least one edge removed. In downstream analyses, cluster matching was either used as individually matched cluster pairs, or by grouping together matches into cross-species cluster modules.

In Extended Data Figure 6b we compared mouse L4 region assignments (zscore>5) against human region assignment, regardless of confidence score to remove the use of mouse in the human region assignment.

### Correlating log2 Fold Change Values

To assess gene expression conservation across cell types, we correlated the log2 fold change of groups of genes between matched cluster pairs. For each species, we calculated the log2 fold change in average normalised expression (CP10K) of orthologous genes between each neuronal L4 cluster and all other neuronal L4 clusters. log2 fold change values of genes expressed in less than 5% of cells both inside the cluster and outside the cluster were set to 0 to avoid inflated values. We grouped genes into gene types based on the classification from the Ingenuity Pathway Analysis (Qiagen), and added neuropeptide annotations. For all gene types with at least 20 expressed genes in a cluster, we calculated Pearson correlation of log2 fold change values from orthologous genes between matched cluster pairs (including genes with at least 10% expression in at least one cluster). To identify GPCRs with the highest conserved enrichment in matched cluster pairs, we plotted the minimum log2 fold change value of the mouse and human cluster, where a high score indicates a high log2 fold change value in both species, and likely conserved expression.

### Expressolog Analysis

To visualise and measure conservation of orthologous genes across species in the DVC, we performed an expressolog analysis similar to^77^. The neuronal cross-species object was subset to modules where at least one cluster was mapped to a DVC region at L4 (total of 60 modules). Gene expression counts were normalised to 10,000 counts per cell, and the average expression per gene per module per species was calculated. Average expression values were log1p normalised. Genes were included in the analysis if their expression was greater than 0.05 in at least two clusters in both species, thus filtering out lowly expressed genes. Pearson correlation of gene expression across DVC cross-species modules was calculated between species, comparing each gene in human with every other gene in mouse, and vice versa. The expressolog score was calculated as in^77^ by calculating the rank-standardised expression similarity of orthologs relative to all other genes in the analysis bidirectionally, and taking the average score. We plot the average expression values of selected genes per species, across cross-species modules, grouping them by major neurotransmitter type, and ordering modules by their mean UMAP coordinate along one dimension of the UMAP. We report both the Pearson r, and expressolog score per gene.

### Trinarisation Scoring to Measure Expression and Conservation

To identify which genes are conserved between matched cluster pairs, we trinarised gene expression per L4 cluster for each species^78^. As done previously^78,79^ we utilised a Bayesian beta-binomial model to calculate the posterior distribution using a weakly informative prior of a = 1.5, b = 2. We annotate a gene as expressed if P(***Θ*** > f) > (1 − PEP), where fraction of cells expressing a gene (f) is 0.1, and the posterior error probability (PEP) is 0.05, and ***Θ*** is the posterior distribution of the underlying population frequency of each gene. The outcome of this is the classification of gene expression data into 3 bins: expressed (score=1), where the posterior probability that the proportion of cells expressing a gene is greater than 95%, not expressed (score = -1), where the posterior probability that the proportion of cells expressing a gene is less than 5%, and uncertain (score = 0), where neither criteria are met. For analyses, we identified a gene as expressed if the trinarisation score is 1, and define likely conserved if a gene has a trinarisation score of 1 in one species, and 1 or 0 in the other species.

## Data Availability

Both raw and processed data objects will be made available at the time of publication.

## Code Availability

Code to generate the reference atlases and for figure plotting will be available at the time of publication.

## Acknowledgements

We thank J. Juul and H. Solvang from Novo for technical support on human brain histology and spatial transcriptomics. We would also like to acknowledge Edinburgh Brain and Tissue Bank for providing human brain tissue samples. We would like to thank the South West Dementia Brain Bank (SWDBB) for providing brain tissue for this study. The SWDBB is part of the Brains for Dementia Research programme, jointly funded by Alzheimer’s Research UK and Alzheimer’s Society and is supported by BRACE (Bristol Research into Alzheimer’s and Care of the Elderly) and the Medical Research Council. Tissue samples and associated clinical and neuropathological data were also supplied by the Parkinson’s UK Brain Bank, supported by Parkinson’s UK—a charity registered in England and Wales (258197) and in Scotland (SC037554). We thank the donors, and donor’s families for donating brain tissue for this study. We would like to acknowledge J. Warner and K. Vickers and the Histology Core at the IMS-MRL, Cambridge UK, R. Schulte and G. Grondys-Kotarba at the Flow Cytometry Core at the CIMR, Cambridge UK, C. Smith at the Tissue and Cell Imaging Core at the IMS-MRL, Cambridge UK, and the Genomics and Bioinformatics Core at the IMS-MRL, Cambridge UK and the Cancer Research UK Cambridge Institute Genomics Core for access to equipment and assistance in histology, flow cytometry and next-generation sequencing. We acknowledge J. Lewis from the IMS-MRL for technical support on mouse perfusion and brain extraction. We thank the IT and Software Group at the Max Planck Institute for Metabolism Research for their support. We thank M. Fiumara, and A. Schleiter for helpful discussions. Illustrations in Figure 1a, 3a, 4e-f, 5e and Extended Data Figures 5, 6c, 7d, 8b and 10a were created using Biorender and are used under licenses: (https://BioRender.com/hic84mi, https://BioRender.com/5dh5j5u, https://BioRender.com/6qqqosw)

## Author Contributions

G.K.C.D, L.S and G.S.H.Y designed and planned the study. G.K.C.D, K.A.L, E.H.R, M.F, and M.T conducted computational analysis and code development. L.S and B.Y.H.L supervised the computational analysis. G.K.C.D, S.H.L, J.A.T and L.A.B contributed to human histological data generation and interpretation. G.K.C.D, S.H.L, S.L, K.R and J.A.T generated the human snRNAseq and ST data. G.K.C.D, S.H.L, V.P.R, T.B, C.B, H-J.C.C, I.C and F.R contributed to mouse snRNAseq and ST data generation. P.R, S.L, M.Q.L, B.Y.H.L, L.S and G.S.H.Y supervised the study. G.K.C.D, K.A.L, L.S, B.Y.H.L and G.S.H.Y wrote the manuscript with the support of all co-authors.

## Corresponding Authors

Correspondence to Lukas Steuernagel and Giles S. H. Yeo

## Extended Data Figure Legends

**Extended Data Figure 1:**
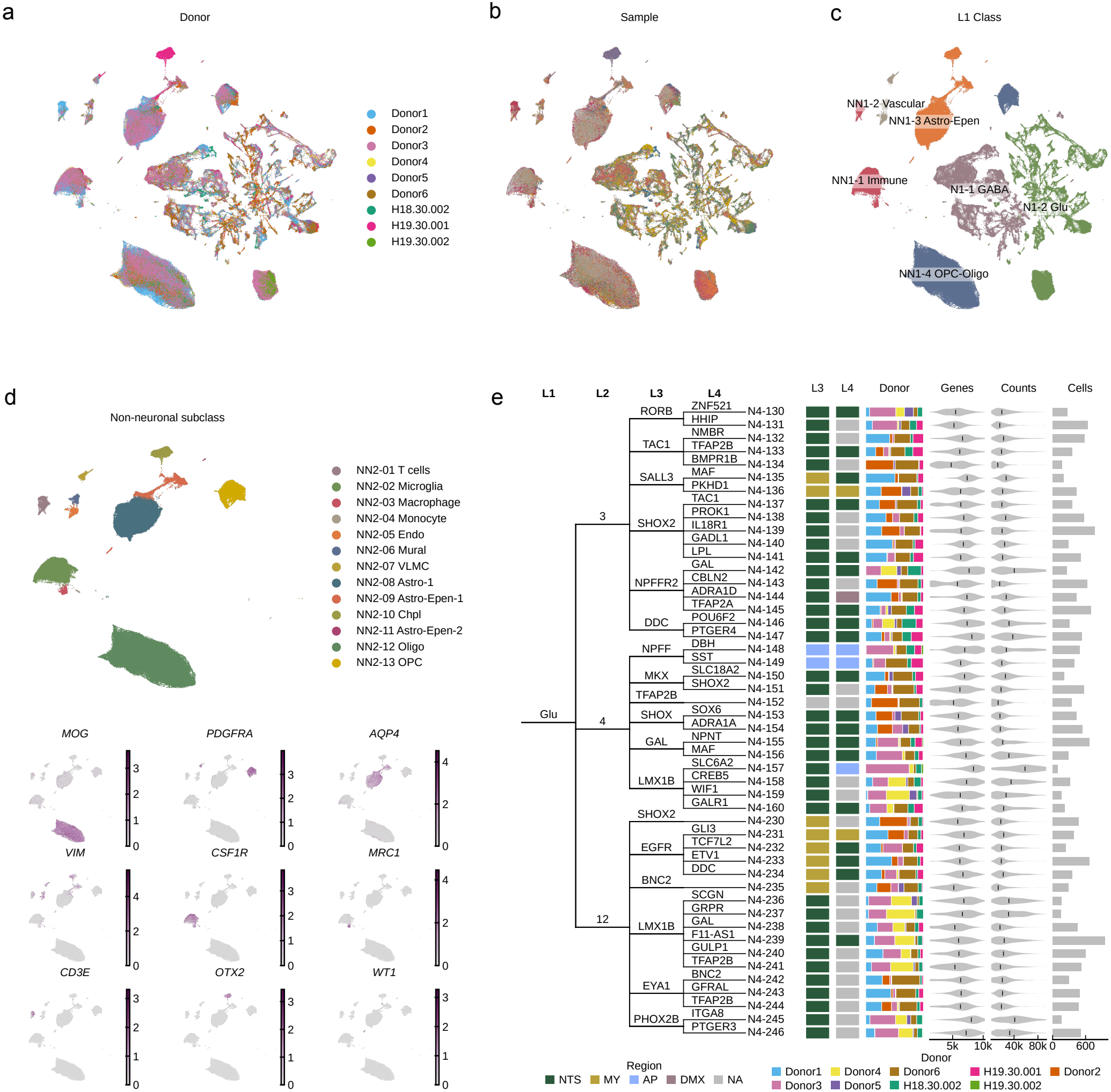
Human HINDMAP snRNAseq Atlas. **(A-C)** UMAP plots of human HINDMAP coloured by (A) donor, (B) sample, and (C) L1 class annotation. **(D)** UMAP plot of non-neuronal clusters coloured by L2 subclass (top). UMAP plots showing expression of canonical non-neuronal marker genes used to identify cell types (bottom). **(E)** Dendrogram plot of glutamatergic neurons in human HINDMAP assigned to DVC domain at L2. The dendrogram shows clustering levels L1-L4, with each branch annotated with the part of the cluster name appended at each level. Region annotations at L3 and L4 are shown in the next two columns, followed by the contribution share of each donor, the number of genes and counts per nucleus and the number of nuclei per cluster. AP = area postrema, NTS = nucleus of the solitary tract, DMX = dorsal motor nucleus of the vagus, MY = medulla.

**Extended Data Figure 2:**
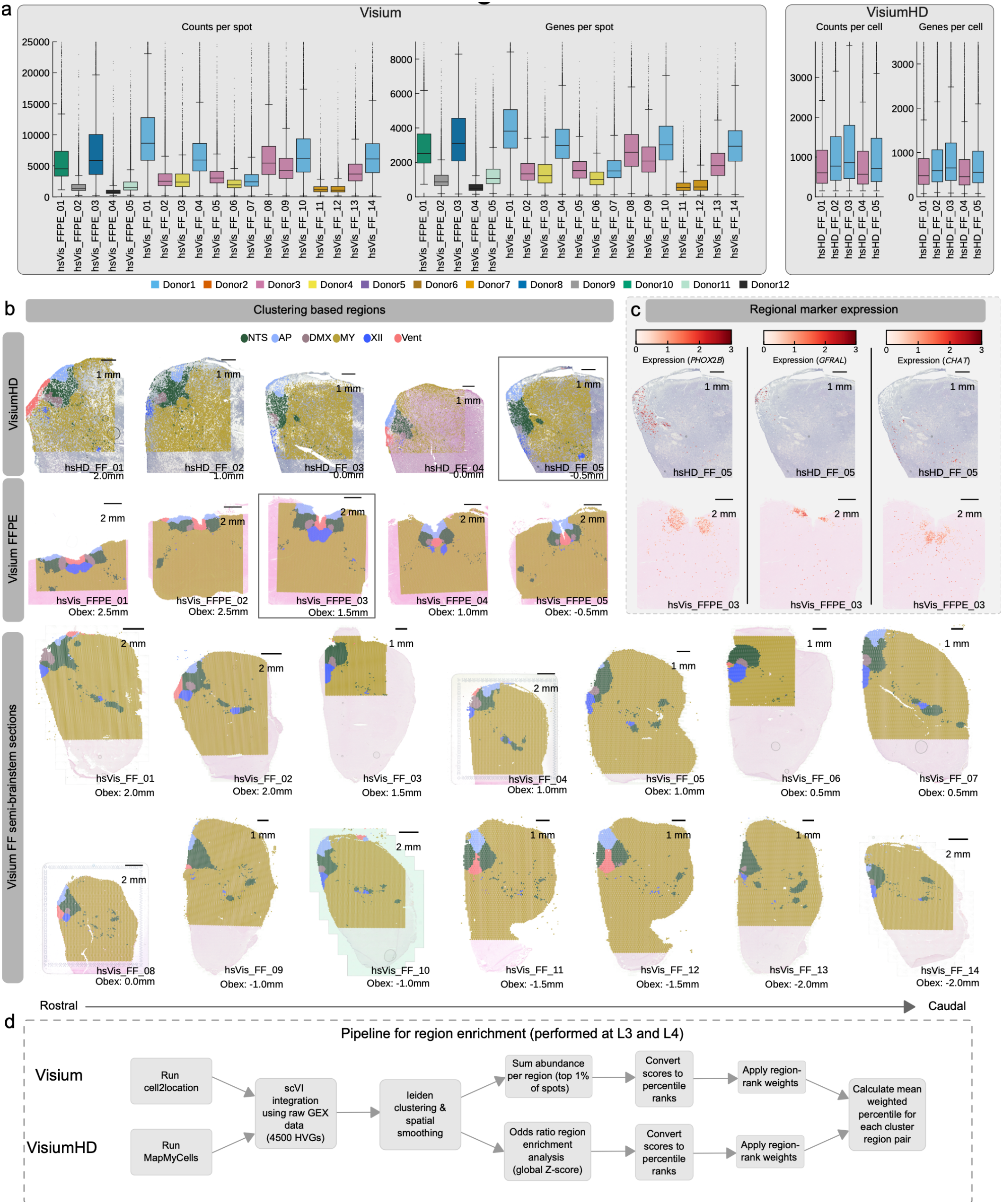
Human HINDMAP ST Data Overview. **(A)** Box and whisker plots showing the number of counts and genes per Visium spot (left) and per VisiumHD spatial cell (right). Boxes are coloured by the donor each section originated from. Boxplots show the 25th, 50th and 75th percentiles with whiskers extending to datapoints up to a maximum of 1.5 times the interquartile range **(B)** Overview of human HINDMAP Visium and VisiumHD sections. Each section is coloured by the region annotation. **(C)** Spatial gene expression plots showing regional marker gene expression in one VisiumHD and one Visium section outlined in (B). Scale max set to 3 log-normalized counts. **(D)** Pipeline overview for the region enrichment analysis in human HINDMAP, combining information from Visium and VisiumHD sections. AP = area postrema, NTS = nucleus of the solitary tract, DMX = dorsal motor nucleus of the vagus, MY = medulla, XII = hypoglossal nucleus, Vent = ventricle.

**Extended Data Figure 3:**
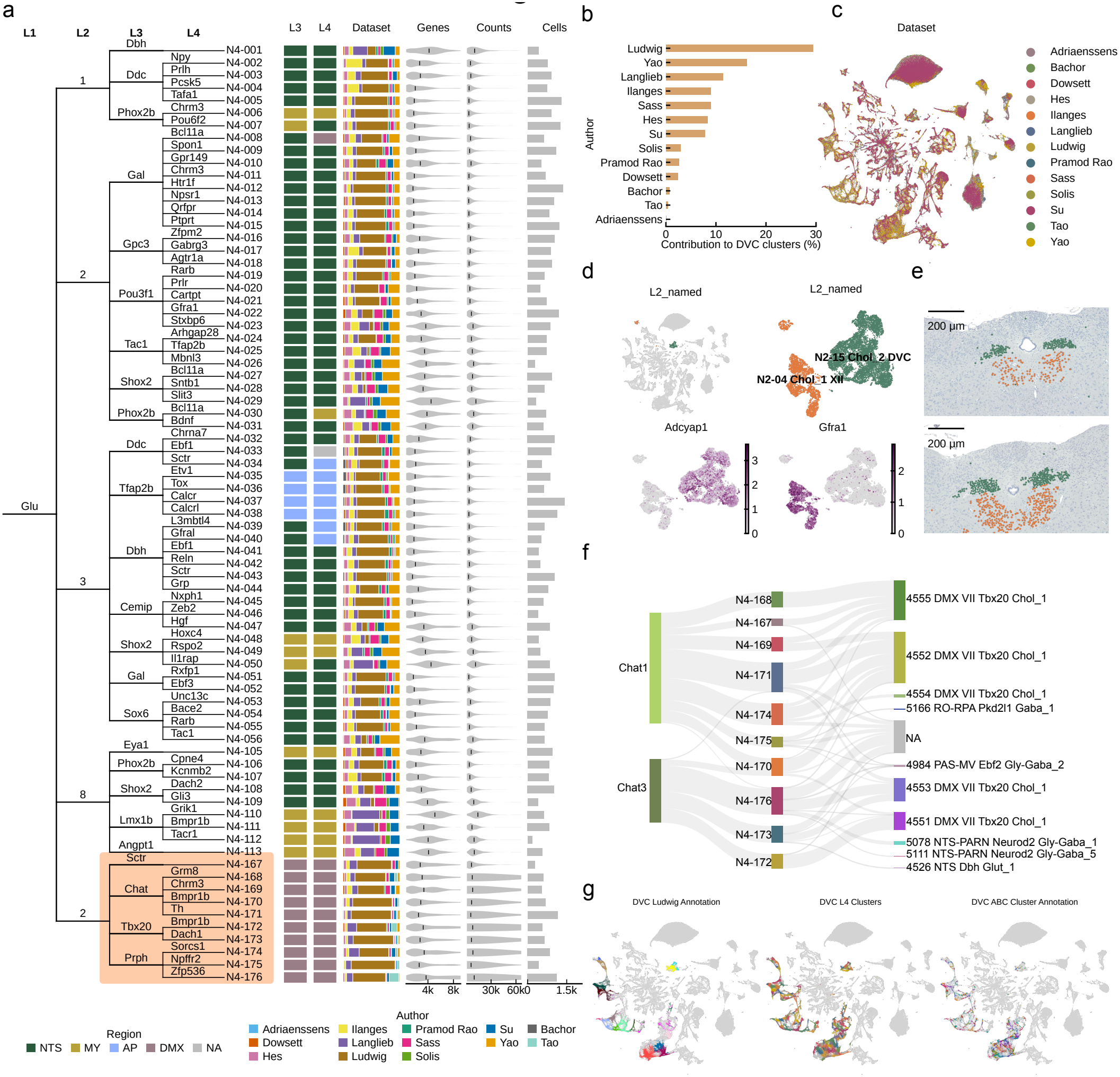
Mouse HindMap snRNAseq Atlas. **(A)** Dendrogram of glutamatergic neurons in mouse HindMap assigned to the DVC domain at L2. The dendrogram shows clustering levels L1-L4, with each branch annotated with the corresponding part of the cluster name appended at each level. Region annotations at L3 and L4 are shown in the next two columns, followed by the contribution share of each dataset, the number of genes and counts per nucleus and number of nuclei per cluster. **(B)** Bar plot showing the percentage contribution of each dataset to DVC mapped clusters. **(C)** UMAP plot of mouse HindMap coloured by dataset origin. **(D)** UMAP plot of mouse HindMap, highlighting the two L2 cholinergic clusters (top left); UMAP plot of a subset of the two L2 cholinergic clusters (top right) and expression of DMX and hypoglossal marker genes (*Adcyap1* and *Gfra1*) in the cholinergic subset. **(E)** Spatial plots showing cells annotated as the two cholinergic L2 clusters (mmHD_FFPE_04, mmHD_FFPE_06). Colours match those in (D). **(F)** Sankey plot showing cluster annotations from Ludwig et al.^30^ (left), L4 mouse HindMap (middle), ABC atlas^19^ (right) of cells originating from N2-04 Chol_2_DVC. Labels from^19,30^ were propagated to all cells in this subclass. Only labels with a confidence score >0.5 were retained. **(G)** UMAP plots showing cluster annotations from Ludwig et al. (left), L4 mouse HindMap (middle) and ABC atlas (right), in DVC mapped clusters. Cluster annotations from^19,30^ are only shown on cells originating from the respective datasets. AP = area postrema, NTS = nucleus of the solitary tract, DMX = dorsal motor nucleus of the vagus, MY = medulla.

**Extended Data Figure 4:**
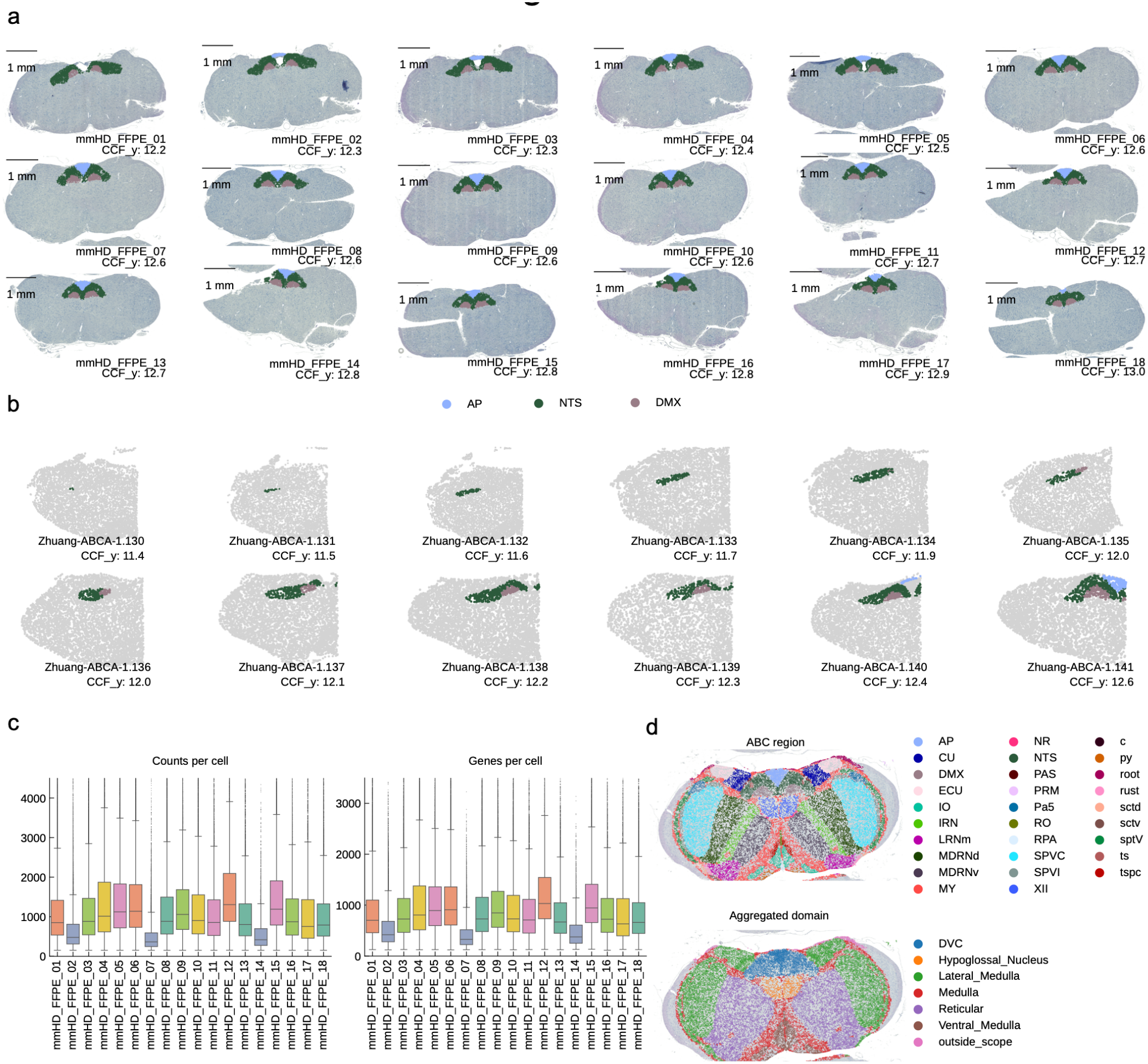
Mouse HindMap ST Dataset Overview. **(A-B)** Overview of the H&E images of 18 newly generated VisiumHD sections in mouse HindMap **(A)**; and the 12 MERFISH sections from^20^ used in mouse HindMap **(B)**. Spatial cells assigned to AP, NTS or DMX regions through CCF alignment are coloured in each plot. **(C)** Box and whisker plots showing the number of counts and genes per cell for each internally generated VisiumHD section. Boxplots show the 25th, 50th and 75th percentiles with whiskers extending to data points up to a maximum of 1.5 times the interquartile range. Boxes are coloured by the VisiumHD slide they originate from. **(D)** Example spatial plot of one VisiumHD section (mmHD_FFPE_09) coloured by the CCFv3 region assignment for each spatial cell (top), and the aggregated domains generated through grouping together regions in similar locations.

**Extended Data Figure 5:**
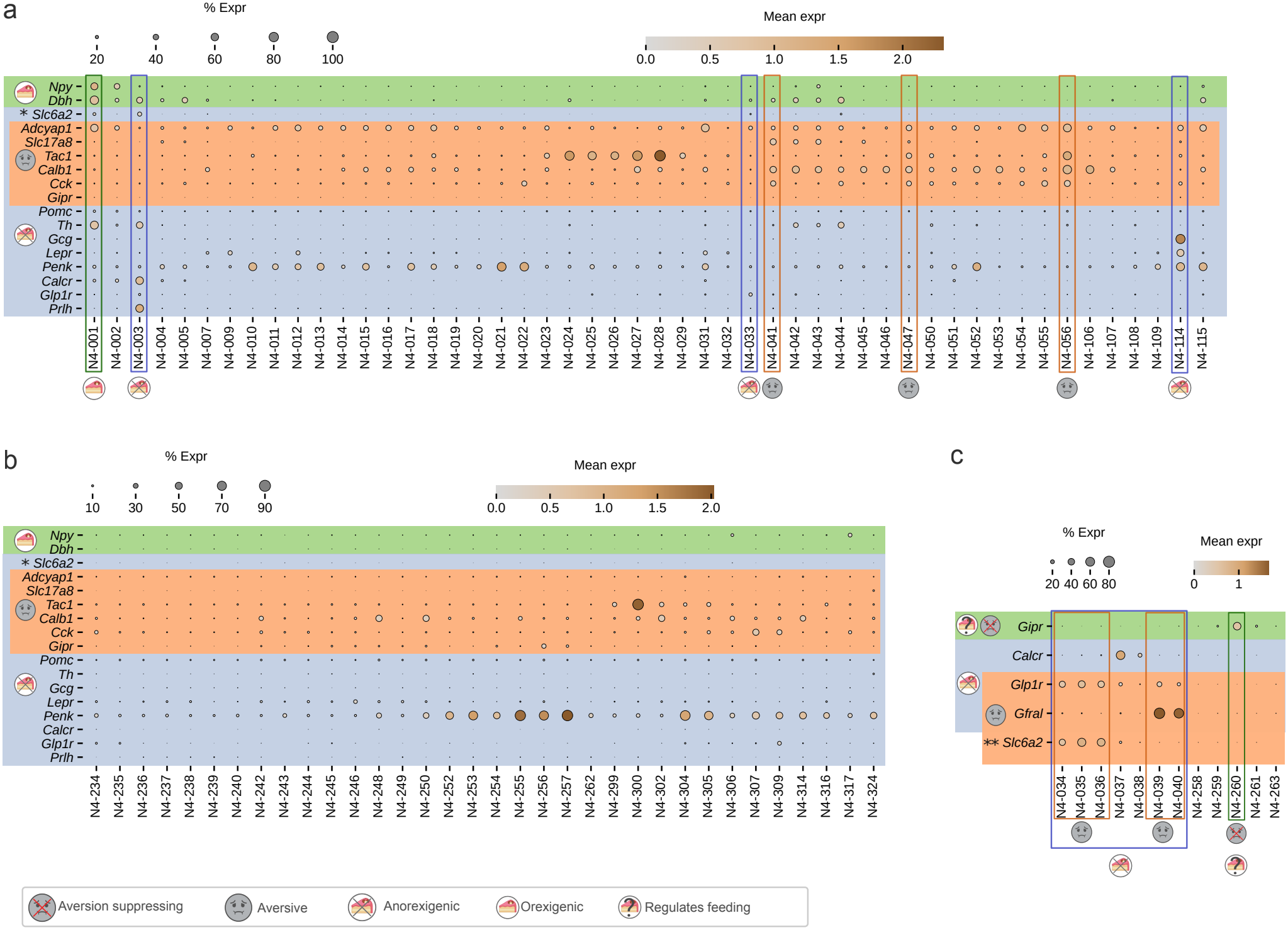
Assigning feeding and aversion functions to mouse DVC clusters. Dot plots showing expression of genes used in mouse Cre-line studies in mouse glutamatergic NTS-mapping **(A)**, GABAergic NTS-mapping **(B)** and AP-mapping **(C)** L4 clusters. The functional association to each Cre-line gene is highlighted through grouping of genes in differently coloured, horizontal boxes, where genes in green are associated with increased food intake, in blue are associated with decreased food intake, and in orange are associated with decreased food intake but also nausea and aversion. \**Slc6a2* in NTS specific studies was assessed for feeding behaviours but not aversion. ** *Slc6a2* in AP specific studies was assessed for aversion but not feeding behaviours. Clusters assigned a function are marked with vertical boxes, and their function is denoted by a symbol below each cluster ID. Schematic elements in all panels created with Biorender.com

**Extended Data Figure 6:**
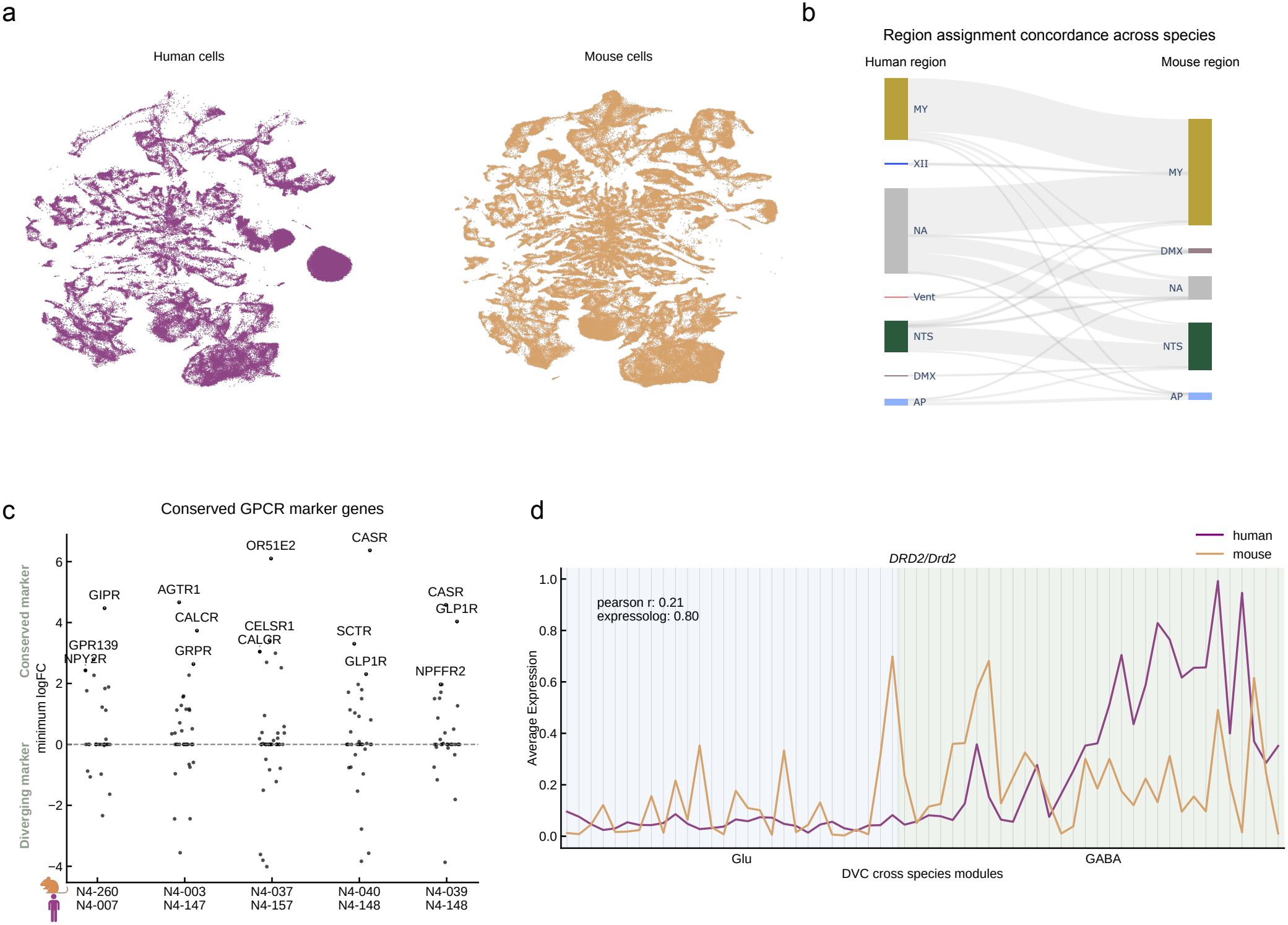
Neuronal cross species comparison. **(A)** UMAP plots of the integrated cross species neuronal dataset, showing only human cells (left) and only mouse cells (right). **(B)** Sankey plot showing the region assignment of the human cluster (left) and mouse cluster (right) for each cluster match pair. **(C)** Strip plot showing the minimum log2 foldchange values (per species) of GPCRs in the five cluster match pairs with the highest GPCR correlation scores. A higher minimum log2 fold change value represents conserved enrichment of the GPCR in a cluster. The top three genes are annotated for each cluster match pair. Schematic elements created with Biorender.com **(D)** Expressolog plot showing the average log-normalised expression of *DRD2/Drd2* in cross species modules where at least one cluster is mapped to the DVC in one species (total of 60 modules). If a module has multiple clusters from the same species, then expression is averaged across all clusters. Purple line shows expression in human clusters, orange line shows expression in mouse clusters. Pearson r correlation is calculated for a gene across all 60 modules. Expressolog score is also calculated and displayed (see Methods).

**Extended Data Figure 7:**
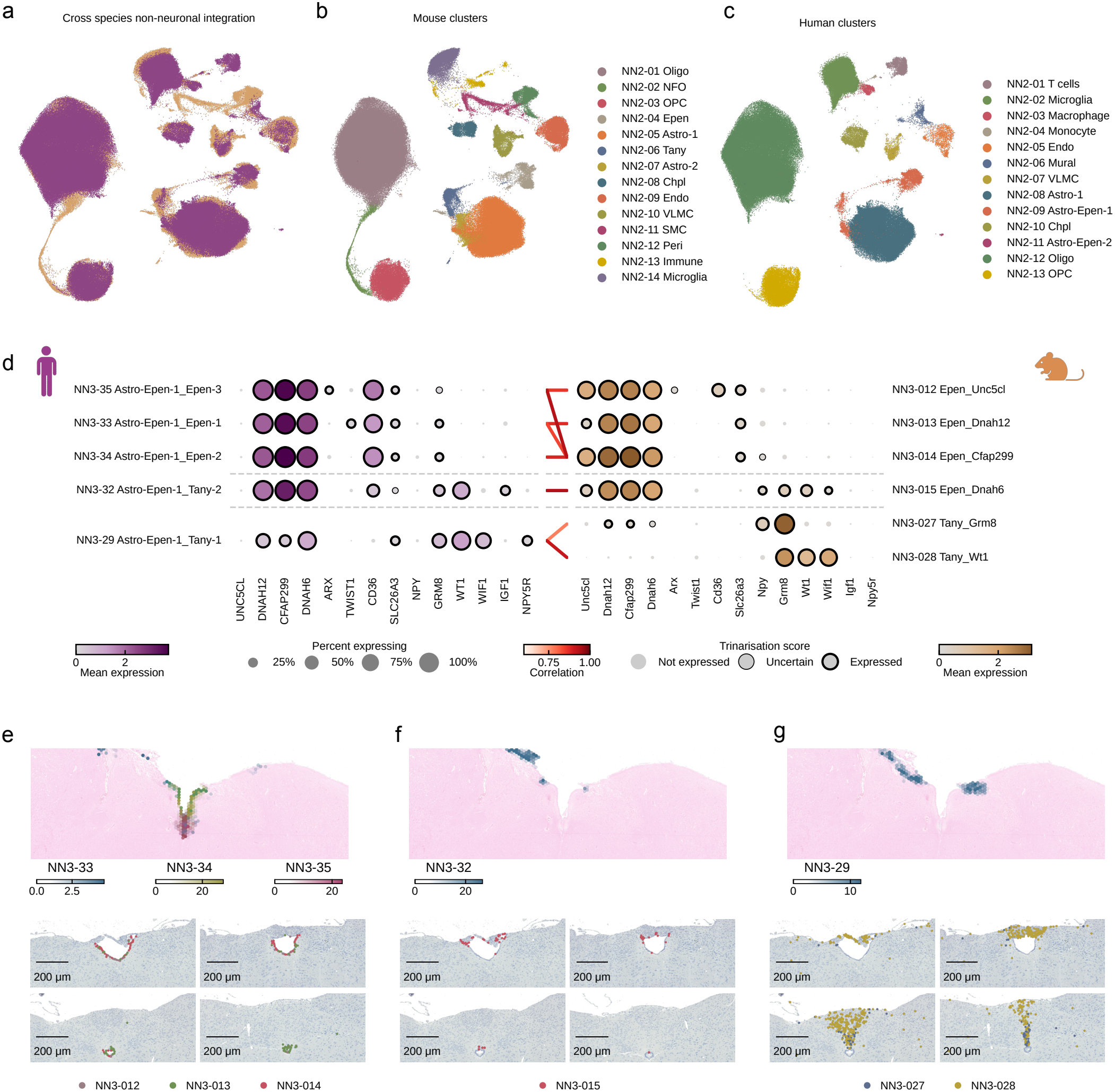
Non-neuronal cross species comparison. **(A)** UMAP plot of the integrated cross-species non-neuronal dataset, coloured by species. **(B-C)** UMAP plots of the integrated cross-species non-neuronal datasets, showing the mouse subset coloured by L2 subclass (B) and human subset coloured by L2 subclass (C). **(D)** Conservation dot plot of ependymal and tanycyte human clusters (left) and their matched mouse clusters (right), showing expression of marker genes. Lines in the middle show cluster matches, with colour indicating the strength of correlation. Thickness of outlines on dots in the dot plot represents the trinarisation score of each gene in each cluster. Schematic elements created with Biorender.com **(E-G)** Spatial plots of human (top) and matched mouse (bottom) clusters for the ependymal (E), ependymal-tanycyte (F) and tanycyte (G) cross-species cluster modules shown in (D). Scale bars for human plots represent the abundance scores from cell2location. Scale bars max value is set to the 99.9 percentile value for each cluster. Slices used: mmHD_FFPE_01, mmHD_FFPE_03, mmHD_FFPE_06, mmHD_FFPE_10, hsVis_FFPE_03.

**Extended Data Figure 8:**
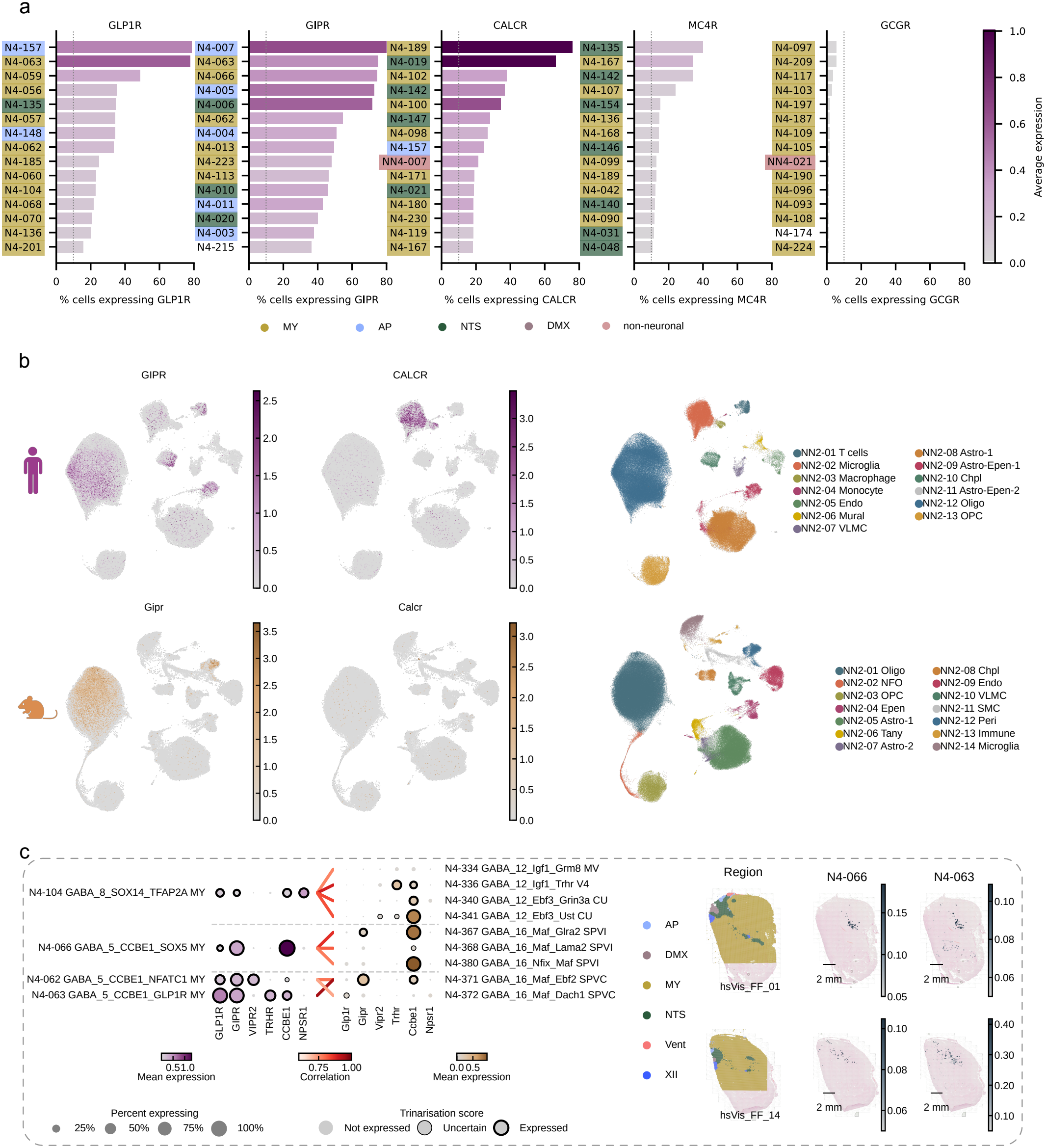
Expression of drug target receptors in HindMap. **(A)** Bar plots showing the percentage of cells in each cluster expressing the five drug target receptors in human HindMap L4 clusters. The top 15 clusters for each gene are shown. Colour of each bar represents the average log-normalised expression in each cluster. Cluster IDs are coloured by the L4 region annotation of each cluster. **(B)** (Left) Expression of *GIPR/Gipr* and *CALCR/Calcr* in the cross-species non-neuronal dataset. (Right) UMAP plots of cross species non-neuronal data coloured by per species L2 subclasses. Schematic elements created with Biorender.com **(C)** (Left) Conservation dot plot of four human clusters showing co-expression of *GLP1R* and *GIPR* (left) and their matched mouse clusters (right), highlighting the expression of marker genes. Lines in the middle show cluster matches, with colour indicating the strength of correlation. Thickness of outlines on dots in the dot plot represents the trinarisation score of each gene in each cluster. (Right) Spatial mapping of N4-066 and N4-063 in two Visium hemi-medulla sections (hsVis_FF_01, hsVis_FF_14). Scale bars for human plots represent the abundance scores from cell2location. Scale bars max value is set to the 99.5% value for each cluster and min value is set to 0.05.

**Extended Data Figure 9:**
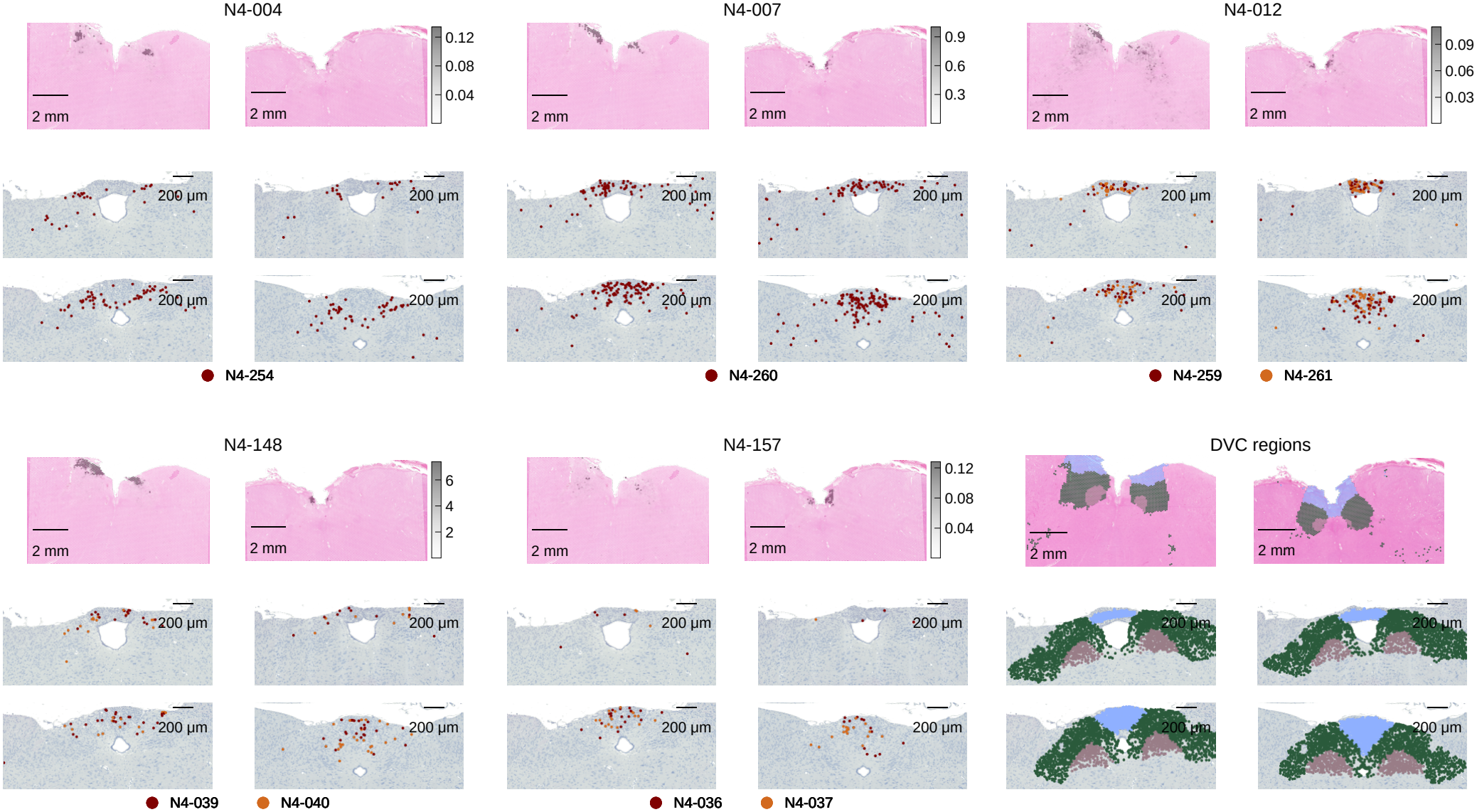
Drug target receptor clusters in the AP. Spatial plots showing the location of human AP mapping clusters and their matched mouse clusters. Scale bars max value is set to the 99.9 percentile value for each cluster and min value is set to 20 percentile value for each cluster.

**Extended Data Figure 10:**
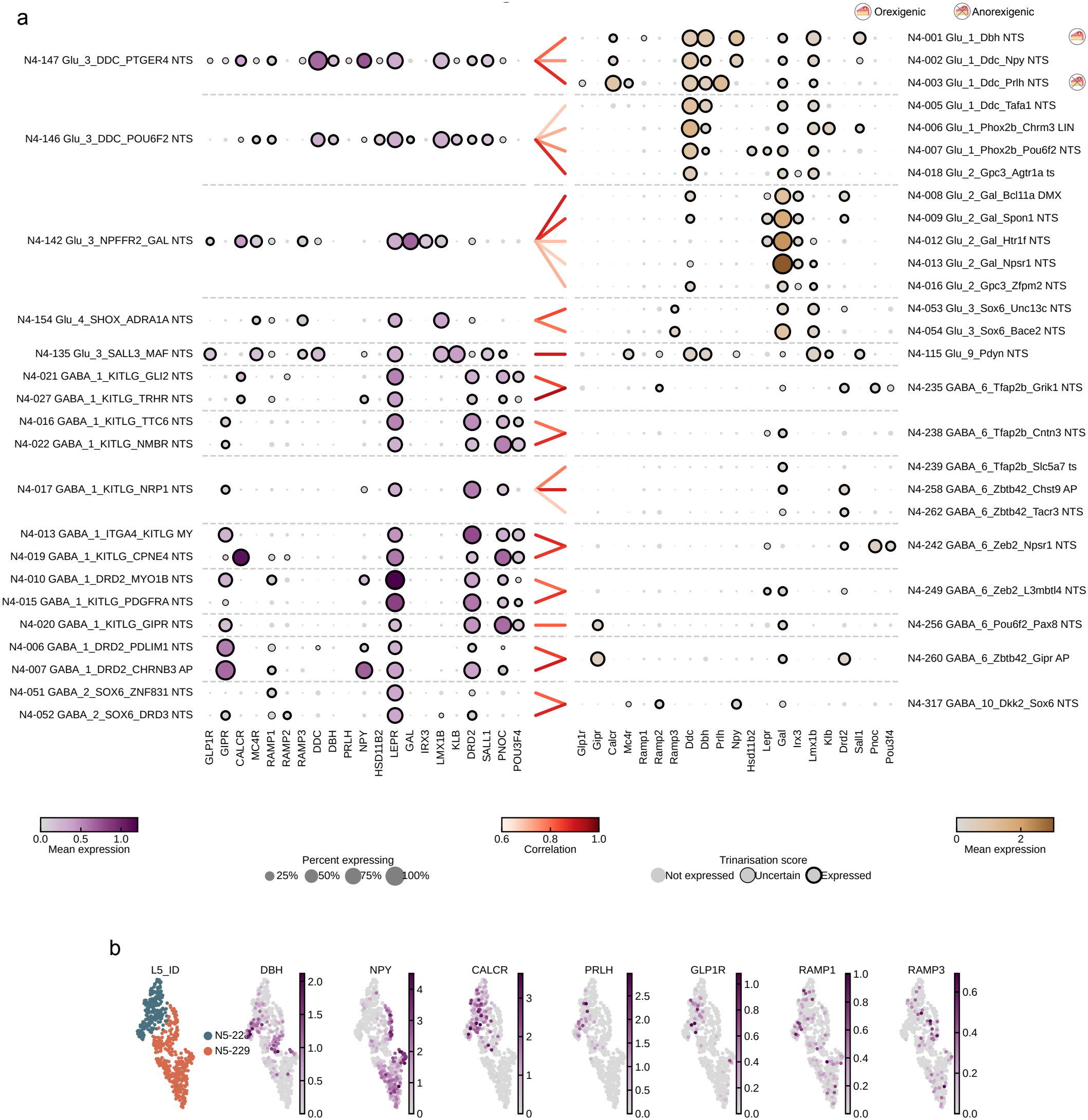
Drug target receptor clusters in the NTS. **(A)** Conservation dot plot of NTS-mapped human clusters expressing drug target receptors (left) and their matched mouse clusters (right), showing expression of marker genes. Lines in the middle represent cluster matches, with colour representing the correlation. Thickness of outlines on dots in the dot plot represents the trinarisation score of each gene in each cluster. Schematic elements created with Biorender.com **(B)** UMAP plot showing a subset with human HindMap L4 cluster N4-147, coloured by L5 subtype, and expression of *DBH*, *NPY*, *CALCR* and *PRLH*.

## References

1. Zhang, C. et al. Area Postrema Cell Types that Mediate Nausea-Associated Behaviors. Neuron 109, 461–472.e5 (2021).

2. Holt, M. K. The ins and outs of the caudal nucleus of the solitary tract: An overview of cellular populations and anatomical connections. J. Neuroendocrinol. 34, (2022).

3. Tao, J. et al. Highly selective brain-to-gut communication via genetically defined vagus neurons. Neuron 109, 2106–2115.e4 (2021).

4. Ludwig, M. Q., Todorov, P. V, Egerod, K. L., Olson, D. P. & Pers, T. H. Single-Cell Mapping of GLP-1 and GIP Receptor Expression in the Dorsal Vagal Complex. Diabetes 70, 1945–1955 (2021).

5. Gabery, S., et al. Semaglutide lowers body weight in rodents via distributed neural pathways. JCI Insight 5, (2020).

6. Huang, K.-P. et al. Dissociable hindbrain GLP1R circuits for satiety and aversion. Nature 632, 585–593 (2024).

7. Feetham, C. H. et al. Downstream interaction by glucagon-like peptide-1 and glucose-dependent insulinotropic polypeptide agonism is required for synergistic effects on body weight. Mol. Metab. 99, 102214 (2025).

8. Figueredo Burgos, N. S. et al. Opposing GIPR brainstem circuits differentially control feeding behaviour. bioRxiv 2026.07.01.735388 (2026) doi:10.64898/2026.07.01.735388.

9. Lewis, J. E. et al. Distinct brain regions mediate regulation of food intake in response to GIPR agonism or antagonism. Nat. Metab. 8, 1669–1678 (2026).

10. Lau, D. C. W. et al. Once-weekly cagrilintide for weight management in people with overweight and obesity: a multicentre, randomised, double-blind, placebo-controlled and active-controlled, dose-finding phase 2 trial. The Lancet 398, 2160–2172 (2021).

11. Wharton, S. et al. Efficacy and safety of co-administered cagrilintide–semaglutide (CagriSema) 1·7 mg each and 1·0 mg each in adults with overweight or obesity (REDEFINE 9): a multicentre, randomised, double-blind within-dose-level, placebo-controlled, parallel-group, phase 3b trial. Lancet Diabetes Endocrinol. 10.1016/S2213-8587(26)00275-5 (2026) 10.1016/S2213-8587(26)00275-5.

12. Garvey, W. T. et al. Coadministered Cagrilintide and Semaglutide in Adults with Overweight or Obesity. New England Journal of Medicine 393, 635–647 (2025).

13. Gasiorek, A. et al. Safety, tolerability, pharmacokinetics, and pharmacodynamics of the first-in-class GLP-1 and amylin receptor agonist, amycretin: a first-in-human, phase 1, double-blind, randomised, placebo-controlled trial. The Lancet 406, 135–148 (2025).

14. Coll, A. P. et al. GDF15 mediates the effects of metformin on body weight and energy balance. Nature 578, 444–448 (2020).

15. Hes, C. et al. GDNF family receptor alpha-like (GFRAL) expression is restricted to the caudal brainstem. Mol. Metab. 91, 102070 (2025).

16. Sabatini, P. V et al. GFRAL-expressing neurons suppress food intake via aversive pathways. Proceedings of the National Academy of Sciences 118, e2021357118 (2021).

17. Groarke, J. D. et al. Ponsegromab for the Treatment of Cancer Cachexia. New England Journal of Medicine 391, 2291–2303 (2024).

18. Siletti, K. et al. Transcriptomic diversity of cell types across the adult human brain. Science (1979). 382, (2023).

19. Yao, Z. et al. A high-resolution transcriptomic and spatial atlas of cell types in the whole mouse brain. Nature 624, 317–332 (2023).

20. Zhang, M. et al. Molecularly defined and spatially resolved cell atlas of the whole mouse brain. Nature 624, 343–354 (2023).

21. Ludwig, M. Q. et al. A cross-species atlas of the dorsal vagal complex reveals neural mediators of the effects of cagrilintide on energy balance. Nat. Metab. 8, 1350–1367 (2026).

22. Dowsett, G. K. C. et al. A survey of the mouse hindbrain in the fed and fasted states using single-nucleus RNA sequencing. Mol. Metab. 53, 101240 (2021).

23. Hes, C. et al. A unified rodent atlas reveals the cellular complexity and evolutionary divergence of the dorsal vagal complex. Elife 14, RP106217 (2025).

24. Reiner, B. C. et al. Single nuclei RNA sequencing of the rat AP and NTS following GDF15 treatment. Mol. Metab. 56, 101422 (2022).

25. Steuernagel, L. et al. HypoMap—a unified single-cell gene expression atlas of the murine hypothalamus. Nat. Metab. 4, 1402–1419 (2022).

26. Feldmann, M. et al. HypoMap3D is an enhanced single-cell and spatial atlas of the mouse hypothalamus. Nature Metabolism (In press).

27. Tadross, J. A. et al. A comprehensive spatio-cellular map of the human hypothalamus. Nature 639, 708–716 (2025).

28. Jiang, W. et al. Brainstem GLP-1 neurons modulate physiological satiation and drive sustained weight loss in obese mice. Mol. Metab. 107, 102347 (2026).

29. Wang, Q. et al. The Allen Mouse Brain Common Coordinate Framework: A 3D Reference Atlas. Cell 181, 936–953.e20 (2020).

30. Ludwig, M. Q. et al. A genetic map of the mouse dorsal vagal complex and its role in obesity. Nat. Metab. 3, 530–545 (2021).

31. Gasparini, S., Almeida-Pereira, G., Munuzuri, A. S. P., Resch, J. M. & Geerling, J. C. Molecular Ontology of the Nucleus of Solitary Tract. Journal of Comparative Neurology 532, e70004 (2024).

32. Wang, H. et al. Parallel gut-to-brain pathways orchestrate feeding behaviors. Nat. Neurosci. 28, 320–335 (2025).

33. Chen, J. et al. A Vagal-NTS Neural Pathway that Stimulates Feeding. Current Biology 30, 3986–3998.e5 (2020).

34. Zhang, C., Vincelette, L. K., Reimann, F. & Liberles, S. D. A brainstem circuit for nausea suppression. Cell Rep. 39, 110953 (2022).

35. Adriaenssens, A., et al. Hypothalamic and brainstem glucose-dependent insulinotropic polypeptide receptor neurons employ distinct mechanisms to affect feeding. JCI Insight 8, (2023).

36. Cheng, W. et al. Calcitonin Receptor Neurons in the Mouse Nucleus Tractus Solitarius Control Energy Balance via the Non-aversive Suppression of Feeding. Cell Metab. 31, 301–312.e5 (2020).

37. Cheng, W. et al. NTS Prlh overcomes orexigenic stimuli and ameliorates dietary and genetic forms of obesity. Nat. Commun. 12, 5175 (2021).

38. Zhang, C. Neural pathways of nausea and roles in energy balance. Curr. Opin. Neurobiol. 90, 102963 (2025).

39. Zhong, W., et al. Mechanisms of Nausea and Vomiting: Current Knowledge and Recent Advances in Intracellular Emetic Signaling Systems. Int. J. Mol. Sci. 22, (2021).

40. Lembo, A. et al. Relamorelin Reduces Vomiting Frequency and Severity and Accelerates Gastric Emptying in Adults With Diabetic Gastroparesis. Gastroenterology 151, 87–96.e6 (2016).

41. Gantz, I. et al. Efficacy and Safety of Intranasal Peptide YY3–36 for Weight Reduction in Obese Adults. J. Clin. Endocrinol. Metab. 92, 1754–1757 (2007).

42. Troadec, J.-D., et al. Glial Modulation of Energy Balance: The Dorsal Vagal Complex Is No Exception. Int. J. Mol. Sci. 23, (2022).

43. Kálmán, M., Oszwald, E. & Pócsai, K. Three-plane description of astroglial architecture and gliovascular connections of area postrema in rat: Long tanycyte connections to other parts of brainstem. Journal of Comparative Neurology 531, 866–887 (2023).

44. Sullivan, A. I., Potthoff, M. J. & Flippo, K. H. Tany-Seq: Integrated Analysis of the Mouse Tanycyte Transcriptome. Cells 11, (2022).

45. Nampoothiri, S. et al. IRF7 signalling in tanycytes controls brain–body–immune response across the ovarian cycle. Nat. Metab. 8, 2265–2280 (2026).

46. Ebling, F. J. P. & Lewis, J. E. Tanycytes and hypothalamic control of energy metabolism. Glia 66, 1176–1184 (2018).

47. Zimmermann, T. et al. Survodutide acts through circumventricular organs in the brain and activates neuronal regions associated with appetite regulation. Mol. Metab. 105, 102326 (2026).

48. Jastreboff, A. M. et al. Retatrutide, a Triple Hormone Receptor Agonist, for Treatment of Obesity. New England Journal of Medicine 395, 1781–1793 (2026).

49. Fejzo, M. et al. GDF15 linked to maternal risk of nausea and vomiting during pregnancy. Nature 625, 760–767 (2024).

50. Haack, B. et al. GFRAL genetic variations and circulating GFRAL in hyperemesis gravidarum. iScience 29, 117975 (2026).

51. Suriben, R. et al. Antibody-mediated inhibition of GDF15–GFRAL activity reverses cancer cachexia in mice. Nat. Med. 26, 1264–1270 (2020).

52. Samms, R. J. et al. GIPR Agonism Inhibits PYY-Induced Nausea-Like Behavior. Diabetes 71, 1410–1423 (2022).

53. Smemo, S. et al. Obesity-associated variants within FTO form long-range functional connections with IRX3. Nature 507, 371–375 (2014).

54. Trapp, S. & Brierley, D. I. Brain GLP-1 and the regulation of food intake: GLP-1 action in the brain and its implications for GLP-1 receptor agonists in obesity treatment. Br. J. Pharmacol. 179, 557–570 (2022).

55. Institute, A. Isolation of Nuclei from Brain Tissue Using Gradient Centrifugation for Myelin Depletion for 10x Genomics Platform. protocols.io 10.17504/protocols.io.5qpvok1exl4o/v1 (2024) doi:dx.doi.org/10.17504/protocols.io.5qpvok1exl4o/v1.

56. grant, L. B. Isolation of Nuclei from Adult Human Brain Tissue for 10x Genomics Platform. protocols.io 10.17504/protocols.io.y6rfzd6 (2019) doi:dx.doi.org/10.17504/protocols.io.y6rfzd6.

57. Bachor, T. P. et al. Identification of AgRP cells in the murine hindbrain that drive feeding. Mol. Metab. 80, 101886 (2024).

58. Ilanges, A. et al. Brainstem ADCYAP1+ neurons control multiple aspects of sickness behaviour. Nature 609, 761–771 (2022).

59. Langlieb, J. et al. The molecular cytoarchitecture of the adult mouse brain. Nature 624, 333–342 (2023).

60. Sass, F. et al. NK2R control of energy expenditure and feeding to treat metabolic diseases. Nature 635, 987–1000 (2024).

61. De Solis, A. J. et al. Reciprocal activity of AgRP and POMC neurons governs coordinated control of feeding and metabolism. Nat. Metab. 6, 473–493 (2024).

62. Su, Y. et al. Brainstem Dbh+ neurons control allergen-induced airway hyperreactivity. Nature 631, 601–609 (2024).

63. Kaminow, B., Yunusov, D. & Dobin, A. STARsolo: accurate, fast and versatile mapping/quantification of single-cell and single-nucleus RNA-seq data. bioRxiv 2021.05.05.442755 (2021) doi:10.1101/2021.05.05.442755.

64. Fleming, S. J. et al. Unsupervised removal of systematic background noise from droplet-based single-cell experiments using CellBender. Nat. Methods 20, 1323–1335 (2023).

65. Bernstein, N. J. et al. Solo: Doublet Identification in Single-Cell RNA-Seq via Semi-Supervised Deep Learning. Cell Syst. 11, 95–101.e5 (2020).

66. Wolf, F. A., Angerer, P. & Theis, F. J. SCANPY: large-scale single-cell gene expression data analysis. Genome Biol. 19, 15 (2018).

67. Kim, D.-W. et al. Multimodal Analysis of Cell Types in a Hypothalamic Node Controlling Social Behavior. Cell 179, 713–728.e17 (2019).

68. Lopez, R., Regier, J., Cole, M. B., Jordan, M. I. & Yosef, N. Deep generative modeling for single-cell transcriptomics. Nat. Methods 15, 1053–1058 (2018).

69. Fern, X. Z. & Brodley, C. E. Solving cluster ensemble problems by bipartite graph partitioning. in Twenty-first international conference on Machine learning - ICML ’04 36 (ACM Press, New York, New York, USA, 2004). doi:10.1145/1015330.1015414.

70. Liang, S., Liang, Q., Chen, R. & Chen, K. Stratified Test Accurately Identifies Differentially Expressed Genes Under Batch Effects in Single-Cell Data. IEEE/ACM Trans. Comput. Biol. Bioinform. 18, 2072–2079 (2021).

71. Schmidt, U., Weigert, M., Broaddus, C. & Myers, G. Cell Detection with Star-Convex Polygons. in 265–273 (2018). doi:10.1007/978-3-030-00934-2_30.

72. Polański, K. et al. Bin2cell reconstructs cells from high resolution Visium HD data. Bioinformatics 40, (2024).

73. Daniel, S. F. et al. MapMyCells:High-performance mapping of unlabeled cell-by-gene data to reference brain taxonomies. 10.64898/2026.03.06.710160 (2026) doi:10.64898/2026.03.06.710160.

74. Kleshchevnikov, V. et al. Cell2location maps fine-grained cell types in spatial transcriptomics. Nat. Biotechnol. 40, 661–671 (2022).

75. Chiaruttini, N. et al. ABBA+BraiAn, an integrated suite for whole-brain mapping, reveals brain-wide differences in immediate-early genes induction upon learning. Cell Rep. 44, (2025).

76. Stouffer, S. A., Suchman, E. A., DeVinney, L. C., Star, S. A. & Williams, R. M. The American soldier: Adjustment during army life. (Studies in social psychology in World War II), Vol. 1. in (1949).

77. Suresh, H. et al. Comparative single-cell transcriptomic analysis of primate brains highlights human-specific regulatory evolution. Nat. Ecol. Evol. 7, 1930–1943 (2023).

78. Zeisel, A. et al. Molecular Architecture of the Mouse Nervous System. Cell 174, 999–1014.e22 (2018).

79. Shafer, M. E. R., Sawh, A. N. & Schier, A. F. Gene family evolution underlies cell-type diversification in the hypothalamus of teleosts. Nat. Ecol. Evol. 6, 63–76 (2022).

